# Matroids reveal structural sources of robustness via sparse invariants in general chemical reaction networks

**DOI:** 10.64898/2026.12.17.774977

**Authors:** Ahmad Mokhtar, Haripriya Sridharan, Robyn P. Araujo

**Affiliations:** School of Mathematics and Statistics, University of Melbourne, Melbourne, VIC 3000, Australia; ARC Centre of Excellence for the Mathematical Analysis of Cellular Systems (MACSYS)

**Author notes:** These authors contributed equally to this work (Ahmad Mokhtar, Haripriya Sridharan).

**Keywords:** chemical reaction networks, matroids, robustness, complex networks, systems biology

## Abstract

The transformation of biology into a predictive science, through the mathematical elucidation of complex chemical reaction networks (CRNs) within living cells, is a grand challenge of 21st-century science. Until now, our ability to comprehensively analyse cellular CRNs, and detect biologically crucial functions such as concentration robustness or multistationarity, has been limited to particularly simple CRNs, and CRNs characterised by low values of a topological invariant known as deficiency. Here we develop a matroid-theoretic framework that provides a definitive characterisation of sparse steady-state invariants, and their connection to CRN structure, for networks of arbitrary size and complexity, of arbitrary deficiency, and with arbitrary complex factorisable kinetics. We demonstrate that established mathematical results that pertain to distinguished CRN classes satisfying special conditions, such as the Shinar-Feinberg theorem for deficiency-one mass-action CRNs, or deficiency zero theorems, or CRNs with a ‘partitioning kernel basis’, emerge naturally as simple special cases within our general framework. We apply our method to several biologically important examples, including a deficiency-nine CRN involved in *E. Coli* central carbon metabolism, revealing previously unrecognised instances of concentration robustness, and concentration ratio robustness, which are inaccessible to previous methods. This unique mathematical viewpoint opens up new possibilities to understand the functional consequences of the large and highly complex CRN structures that can exist in nature.

## 1 Introduction

At each moment, every living cell on Earth is sensing and interpreting a complex cocktail of molecules and physical obstacles in its surroundings. The cell must make sense of this information, ‘decide’ on an appropriate response, and engage with its environment – often in highly sophisticated and orchestrated ways, requiring a high level of coordination and even spatial awareness. Ultimately the cell’s functional sophistication derives from the regulation of its internal chemical reaction networks (CRNs), comprising complex and intricate interactions and post-translational modifications of intracellular molecules, mostly proteins. The pre-eminent brass-ring problem at the heart of cellular signalling research today is the quest for fundamental ‘design rules’ that connect the structure of these CRNs to their function, and to identify CRN ‘design spaces’ that can support essential biological functionalities such as concentration robustness [SF10; CGK20], robust perfect adaptation (RPA) [AL18; AL23b; AL23a], signalling switches (e.g. arising from bistability [TF21; CTF06; JA21]), and oscillations [DK09; BSV26]. These mathematical principles are, in essence, the rules of life, and constitute a major unsolved problem in the life sciences.

CRNs characterised by low values (zero or one) of a topological invariant known as deficiency have access to a rich body of mathematical theorems, which can definitively characterise their dynamical and/or steady-state properties on the basis of CRN structure. But no general theory has been available until now for CRNs with deficiency greater than one, which has profoundly constrained our ability to understand the functional possibilities of the complex networks that exist in nature – and especially within individual living cells – where intracellular CRN deficiencies (e.g. in the regulation of central metabolism) frequently exceed one hundred, and can even exceed one thousand [LKN23].

Since Shinar and Feinberg’s discovery of a sufficient condition for absolute concentration robustness (ACR) for deficiency-one CRNs with mass-action kinetics [SF10, Theorem S3.15], there has been a surge of interest in the discovery of a certain class of steady-state CRN invariants [Gun10] – sometimes referred to as complex-linear invariants [Kar+12], or Type 1 invariants [Dic16]. Karp et al. [Kar+12, Corollary 1], for instance, discovered two key polynomial invariants – a binomial and a trinomial – which together reveal the presence of ACR in the phosphorylated response regulator of the deficiency-two EnvZ-OmpR CRN. But discovery of these specific polynomials required prior knowledge of the relevant CRN complexes in order to guide the linear projection of the CRN rate equations onto these specific complexes and their associated mass-action monomials. Cappelletti et al. [CGK20] were able to demonstrate the presence of robust perfect adaptation (RPA) in certain CRN species, and calculated an associated integral variable, by testing for the existence of special binomials in the linear span of the species-rate-functions, for which the two associated CRN complexes differ in a single (RPA-capable) species – in essence, a control-theoretic formulation corresponding to the conditions of the Shinar-Feinberg theorem mentioned above.

An alternative approach to steady-state CRN invariants has emerged for a special class of CRNs whose complex-to-species rate matrix admits a partitioning kernel basis (see [CK15; Pér+12]). Perez-Millan et al. [Pér+12] have shown that mass-action CRNs of this type are characterised by a steady-state ideal that is generated by binomials. As a consequence, this special class of CRNs exhibits toric steady-states, admitting monomial parametrisations and straightforward criteria for assessing capacity for positive real steady-states and multistationarity. Although the *n*-site phosphorylation CRN has been shown to satisfy this special partitioning kernel basis criterion [Pér+12, Condition 3.1 & Theorem 4.3], very few CRNs in living cells can satisfy this exceedingly restrictive condition in practice. Even the extremely small and simple deficiency-two EnvZ-OmpR motif in the *E. Coli* membrane fails to satisfy the condition (see our Figure 5 and accompanying analysis in Section 5.1).

Here we introduce a new matroid-based viewpoint to clarify the relationship between CRN structure and its sparse steady-state invariants. In contrast to previous methods, our approach requires no prior knowledge of which complexes to analyse, involves no Gröbner basis computations, is not limited to particular values of deficiency, and places only a very broad assumption on the form of the reaction kinetics. We start by observing that for any complex-factorisable kinetics (see Definition 2.10), the species-formation-rate function factors (see Section 2.2) and using this factorisation, we associate two matroids to each CRN – a *complex matroid* on the reactant complexes and a *reaction matroid* on the reactions. We show that the circuits of these two matroids are in canonical bijection, and, away from an algebraic set of positive codimension in the space of reaction rate constants, both are independent of specific choices of rate constants.

While matroids have previously been associated with CRNs through the algebraic matroid of the steady-state variety [Mac+15; Gro+16; FS25], the complex (respectively reaction) matroids we introduce are completely different. The former is on the set of species and keeps track of those elimination ideals of the steady-state variety that are non-trivial, while our matroids are on the set of reactant complexes (respectively reactions) and are support matroids of linear spaces recording sparsity patterns of the invariants.

Our approach leverages the existing theory of duality for matroids to not just obtain an exhaustive catalogue of kinetics-agnostic sparse invariants via cocircuits but link this catalogue to the structure of the CRN through the dual notion of circuits. In this way, we unify some previously discovered results on CRNs in a single framework, allowing us to generalise them in a natural way. Some key contributions of this paper include:

i. Defining the complex and reaction matroids of a CRN, showing genericity in the rate constants, and systematically obtaining all sparse kinetics-agnostic steady-state invariants (Propositions 2.39 and 3.6);
ii. An extension of Shinar-Feinberg’s deficiency-one theorem [SF10, Theorem S3.15] to arbitrary deficiency and complex factorisable kinetics in Corollaries 4.13 and 4.17 yielding criteria for ACR;
iii. Introducing the notion of concentration ratio robustness (CRR) and giving a sufficient condition for when a CRN exhibits CRR (Definition 4.16 and Corollary 4.18);
iv. An extension of the binomiality of deficiency-zero networks [Pér+12] to any complex-factorisable kinetics, and to a class of deficiency-one networks (Corollaries 4.4 and 4.5);
v. Placing the structural characterisation of linear binomiality (Conradi and Kahle’s result [CK15, Proposition 2.5]) in the language of matroid circuits and cocircuits and extending it to CRNs with complex factorisable kinetics (Corollary 3.9);
vi. A bound on the number of terms of sparse invariants of a CRN (Theorem 4.8); and
vii. A means to detect binomials, and the equivalence classes they form, directly from a diagram of basis circuits (Theorem 4.10, Proposition 4.12).

The paper is organised as follows: Section 2 reviews notions in chemical reaction network theory and matroid theory and introduces the complex and reaction matroids; Section 3 relates cocircuits to sparse invariants and binomiality; and Section 4 relates circuits to network structure and robustness. We apply these results to EnvZ-OmpR and *E. Coli* metabolism in Section 5, and conclude in Section 6.

## 2 Chemical reaction networks and matroids

In this section, we review the background we need from matroid theory and chemical reaction network theory, and use it to define two matroids associated with a chemical reaction network that are central to this paper.

### 2.1 Background and preliminary notions

#### 2.1.1 Chemical reaction networks

We begin by recalling some of the basic definitions and concepts from chemical reaction network theory that are relevant to this paper. First, we fix notation. For a finite set *ℐ* of objects (e.g. species, complexes, or reactions, as defined below), we will denote by ℝ^*ℐ*^ the vector space of real-valued functions on *ℐ*. We usually think of a vector in ℝ^*ℐ*^ as a formal linear combination of the elements of *ℐ* with coefficients in ℝ. For an element *i* ∈ *ℐ*, the standard basis vector *e*_*i*_ ∈ ℝ^*ℐ*^ is the function *e*_*i*_ : *ℐ*→ ℝ sending *i* to 1, and all other elements of *ℐ* to 0. For *v* ∈ ℝ^*ℐ*^ and *i* ∈ *ℐ* we write *v*_*i*_ := *v*(*i*) for the coefficient of *i* in *v*, so that 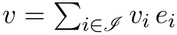.

Given two sets *ℐ*_1_ and *ℐ*_2_ we may describe a linear map *L* : 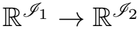 by its matrix with respect to the standard basis vectors of *ℐ*_1_, *ℐ*_2_ after fixing an ordering on the sets *ℐ*_1_, *ℐ*_2_. We interchangeably use *L* for both the map and the corresponding matrix, in which case we implicitly assume that we have fixed an ordering on the sets *ℐ*_1_, *ℐ*_2_. We write ℤ^*ℐ*^, 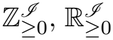 and 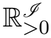 for the subsets of ℝ^*ℐ*^ consisting of functions with values in ℤ, ℤ_*≥*0_, ℝ_*≥*0_ and ℝ_*>*0_, respectively.

##### Definition 2.1.

A *chemical reaction network* (*CRN*, for short) is a triple *N* = (*S, C, ℛ*) consisting of a finite set *S* of *species*, a finite set 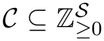 of *complexes*, and a set *ℛ* ⊆ (*C* × *C*) \ {(*y, y*) : *y* ∈ *C*} of *reactions*. We write a reaction (*y, y*^*′*^) ∈ *ℛ* as *y* → *y*^*′*^ and call *y* its *reactant* (or *source*) complex, *y*^*′*^ its *product* complex, and *y*^*′*^ −*y* ∈ ℤ^*S*^ its *reaction vector*. We also set *n* = |*C*| and *r* = |*ℛ*| where | · | denotes the cardinality of a finite set.

##### Definition 2.2.

For a CRN (*S, C, ℛ*), the linear map *Y* : ℝ^*C*^ → ℝ^*S*^ is the complexes-to-species bookkeeping map, which sends *e*_*y*_ to 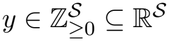 for every *y* ∈ *C*. The *incidence map I* : ℝ ^*ℛ*^ → ℝ ^*C*^ sends 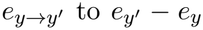 for every *y* → *y*^*′*^ ∈ *ℛ*.

After fixing an ordering on *S, C*, and *ℛ*, the *stoichiometric matrix S* is the |*S*| × | *ℛ*| matrix of the map *Y I* : ℝ^*ℛ*^ → ℝ^*S*^ . The column of *S* indexed by *y* → *y*^*′*^ is *y*^*′*^ − *y*. Its image im *S* = span{*y*^*′*^−*y* : *y* → *y*^*′*^ ∈ *ℛ*} is called the *stoichiometric subspace*, and we denote its dimension by *s*.

We may view (*C, ℛ*) as a directed graph with *C* the set of nodes and *ℛ* the set of directed edges. The connected components of this graph are the *linkage classes* and its strongly connected components are the *strong linkage classes* (SLCs). We write *ℓ* for the number of linkage classes of the graph of the network.

##### Definition 2.3

(Terminal SLC). A strong linkage class Λ is *terminal* if there is no reaction *y* → *y*^*′*^ with *y* ∈ Λ and *y*^*′*^ ∉ Λ; that is, Λ has no exit reactions. Otherwise Λ is *non-terminal*. We write *t* for the number of terminal strong linkage classes.

##### Definition 2.4

(Deficiency). The *deficiency* of a CRN is defined to be *δ* = *n*−*ℓ*−*s*, where *n, ℓ* and *s* are the number of complexes, the number of linkage classes, and the dimension of the stoichiometric subspace, respectively.

##### Example 2.5.

Consider the CRN given by the directed graph

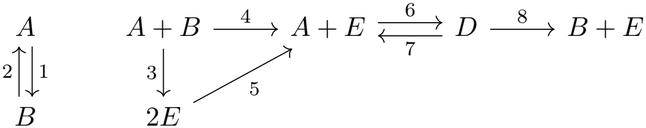

This network has 4 species *S* = {*A, B, D, E*}, 7 complexes *C* = {*A, B, A*+ *B*, 2*E, A* + *E, D, B* + *E*}, and 8 reactions. There are two linkage classes {*A, B*}, {*A* + *B*, 2*E, A* + *E, D, B* + *E*} and two terminal strong linkage classes {*A, B*}, {*B* + *E*}. The stoichiometric subspace has dimension 4, and the deficiency is *δ* = 8 −2 −4 = 2.

Although the deficiency is defined by a simple count, it also has a helpful structural interpretation, which the following known lemma makes precise (see, e.g., [Fei19, Prop. 16.2.1]).

##### Lemma 2.6.

*For any CRN, δ* = dim(ker *Y* ∩ im *I*). *In particular δ* ≥ 0, *and δ* = 0 *if and only if Y is injective on* im *I*.

*Proof*. We consider (*C, ℛ*) as a directed graph with *n* vertices and *ℓ* connected components. It is a basic fact that the incidence matrix of such a graph has rank *I* = *n* −*ℓ*. By applying the rank-nullity theorem to the map *Y* |_im *I*_ : im *I* → ℝ^*S*^, and using *S* = *Y I*, we get

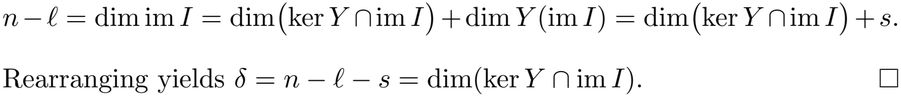

The above lemma immediately lends structural meaning to deficiency. A vector *v* ∈ ℝ^*ℛ*^ lies in ker *I* when the reactions, weighted by the components of *v*, have no net effect on any complex; in other words, ker *I* is the cycle space of the reaction graph when viewed as an undirected graph. A vector *v* lies in ker *S* when the weighted reactions have no net effect on any species. Since *S* = *Y I*, we have ker *I* ⊆ ker *S*, and the lemma tells us that deficiency measures how far this inclusion is from an equality.

In this paper, our primary focus is on the steady states of the dynamical system associated with a CRN; that is, whenever the rate of formation of the chemical species is zero. This goal, a priori, requires us to identify and work with reaction rates. The rate of a reaction depends on the concentrations of its reactant species, and typically an assumption is made about its form.

##### Definition 2.7.

We write *C*^*′*^ ⊆ *C* to denote the subset of *reactant complexes*. For *c* ∈ *C*^*′*^ we write *ℛ*_*c*_ = {*y* → *y*^*′*^ ∈ *ℛ* : *y* = *c*}, so that 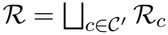. Here ⊔ denotes the disjoint union of sets.

##### Definition 2.8

(Kinetics). A *kinetics* for a CRN (*S, C, ℛ*) assigns to each reaction *y* → *y*^*′*^ ∈ *ℛ* a continuously differentiable *rate function r*_*y→y′*_: 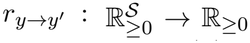 such that 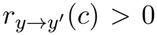 if and only if supp(*y*) ⊂ supp(*c*). We write 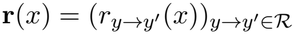 for the resulting flux vector.

A CRN equipped with a kinetics gives rise to a dynamical system as follows: the vector 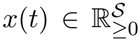 of species concentrations satisfies the system of ordinary differential equations 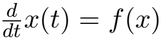 where *f* is the *species-formation-rate* function

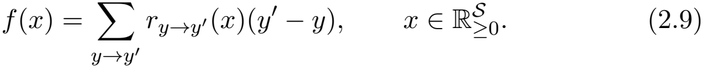

A concentration vector 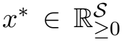 is a steady state of the kinetic system if *f* (*x*^*^ ) = 0. A *positive steady state* is one where all concentrations are positive.

Throughout this paper, we consider CRNs with general kinetics. The only assumption we make about kinetics is that it is *complex factorisable* [HM22]. More precisely,

##### Definition 2.10

(Complex factorisable kinetics). A kinetics for (*S, C, ℛ*) is *complex factorisable* if there are positive functions *θ*_*c*_ : 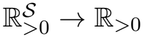 one for each reactant complex *c* ∈ *C*^*′*^, and positive constants 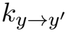 for each reaction *y* → *y*^*′*^ ∈ *ℛ*, known as *reaction rate constants*, such that the reaction rate of *y* → *y*^*′*^ is

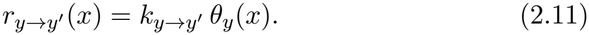

We call the vector 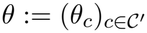 the *factor map*, and write 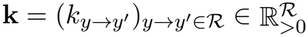.

##### Remark 2.12.

In open CRNs, we may use the null complex ∅ ∈ *C* to capture production/synthesis rates that are independent of the concentrations of all species in the CRN, and degradation rates of molecules. The rate function of a reaction ∅ → *y*^*′*^ ∈ *ℛ* having the null complex as its reactant is then understood to be the constant function 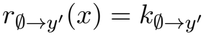, that is *θ*_*∅*_(*x*) = 1.

An example of a complex factorisable kinetics is the *mass action kinetics*, given by 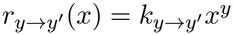. Here *x*^*y*^ is a short-hand notation for 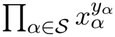 when 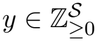. That is, the reaction rate is taken to be proportional to the product of the concentrations of species in the reactant complex. *Michaelis-Menten kinetics* and *Hill kinetics* are also examples of complex factorisable kinetics.

Complex factorisable kinetics, by assigning arbitrary positive functions to reactant complexes, preserves a connection between network structure and kinetics, with great generality - eluding only kinetic frameworks involving strong product inhibition, and some forms of allosteric regulation, where molecules outside the reactant set exert a significant effect on the reaction rate. Moreover, the positive reaction rate constant captures contributions to reaction rate that are entirely independent of reactant concentrations, which could include influences from specific chemical properties of the reactants (e.g. binding affinities), ambient viscosity and molecular crowding, temperature, activation energy, and steric constraints. Concentrations of molecules (e.g. donor nucleotides such as ATP) that contribute to a reaction but exist in such vast excess in the system that they can be taken as constants can also be absorbed into these reaction rate parameters.

##### Example 2.13.

In Example 2.5, letting *x* = (*x*_*A*_, *x*_*B*_, *x*_*D*_, *x*_*E*_) denote the species concentration vector and assuming a complex factorisable kinetics, we obtain a system of 4 differential equations describing 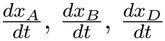 and 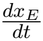. For example the equation corresponding to 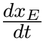 is

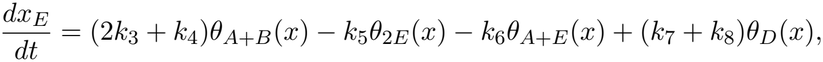

where *k*_*i*_ is the rate constant for reaction *i*. In the particular case of mass action kinetics the equation simply becomes 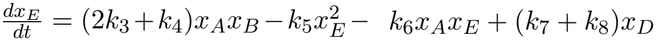. We obtain the steady-state equations by setting all the derivatives to zero. When mass action kinetics is assumed, this will give a system of polynomial equations in *x*, and the solution set is then given by the positive points of a variety in ℝ^*S*^.

There is an equivalent characterisation for complex factorisable systems, for which we need the following definition.

##### Definition 2.14.

The *kinetic matrix* of the reaction graph is the linear map *A*_**k**_ : ℝ^*C*^ → ℝ^*C*^ given on standard basis vectors by

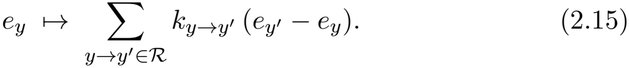

Note that the matrix *A*_**k**_ is the negative transpose of the weighted Laplacian of the reaction graph. The species-formation rate function of a complex factorisable system then has the following presentation [HM22].

##### Proposition 2.16.

*Assume* (*S, C, ℛ*) *has complex factorisable kinetics. If we extend the factor map θ to* ℝ^*C*^ *by making the entries at product-only complexes zero, the species-formation-rate function is*

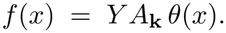

Note that, in the special case of mass action kinetics, *θ* is the vector of monomials 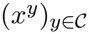.

#### 2.1.2 The tools of matroid theory

Using matroid theory, we can provide a framework for the systematic recording of the sparse invariants at the steady state of a CRN, and for studying their connection to the structure of the network (accounting for stoichiometry). Matroid theory can be described, in a sense, as ‘combinatorial linear algebra’. We need very few concepts from this theory, and we cover them in this section; for a more comprehensive introduction, see, for example [Oxl11].

##### Definition 2.17.

A *matroid M* consists of a finite set *E*, called the *ground set*, together with a collection *I* of subsets of *E*, the *independent sets*, such that

1. ∅ ∈ *I*,
2. if *T* ∈ I and *T* ^*′*^ ⊆ *T* then *T* ^*′*^ ∈ *I*,
3. if *T, T* ^*′*^ ∈ I and |*T* ^*′*^| *<* |*T* |, then *T* ^*′*^ ∪ {*e*} ∈ I for some *e* ∈ *T* \ *T* ^*′*^. The maximal independent subsets of *E* are called the *bases* of *M* .

Bases of a matroid share many properties of bases of vector spaces. For example, any two bases of *M* have the same cardinality, called the *rank* of the matroid and denoted by *r*(*M* ). More generally, the rank of a subset *T* ⊂ *E*, denoted by *r*(*T* ) is the size of a largest independent subset of *T* .

There exists a theory of duality in matroid theory that extends the notions of orthogonality in vector spaces and planar duals of planar graphs. We will often use this duality in the context of CRNs when going back and forth between stoichiometric cycles (see Definition 4.1) and sparse equations (see Definition 3.2).

##### Definition 2.18

(Dual matroid). For a matroid *M* defined on the ground set *E*, its *dual M*^*\**^ is the matroid on the same ground set *E* whose sets of bases are the complements of the bases of *M* in *E*.

It is a standard fact that the dual of *M* exists, is unique, and that *M* = (*M*^*\**^)^*\**^. Many notions defined for a matroid have dual counterparts. For instance, the dual counterpart to rank is the *corank* of a matroid *M* defined as the rank *r*(*M*^*\**^) = |*E*| − *r*(*M* ) of the dual matroid.

The following example of a matroid is pertinent to us. Throughout this section, we let *A* denote an *m* × *n* matrix over a field K with column index set *E* = {1, …, *n*} and rank *r*.

##### Definition 2.19.

The *column matroid M* (*A*) is the matroid on the ground set *E*, whose independent sets are the subsets *T* ⊆ *E* such that the columns of *A* corresponding to the indices in *T* are linearly independent.

The following concepts are important to this work:

##### Definition 2.20.

(Circuits and cocircuits). A *circuit* of a matroid *M* on the ground set *E* is a minimal dependent subset of *E*. A *cocircuit* of *M* is a circuit of *M*^*\**^. Equivalently, a cocircuit of *M* is a minimal subset of *E* whose removal drops the rank of *E*.

Circuits and cocircuits have a particular identity in column matroids, as we see in the proposition below.

##### Proposition 2.21.

*Let M* (*A*) *be the column matroid of a matrix A. Then*

i. *the circuits of M* (*A*) *are exactly the minimal supports of nonzero vectors of* ker *A;*
ii. *the cocircuits of M* (*A*) *are exactly the minimal supports of nonzero vectors of* rowspan(*A*).

*Proof*. The proof of part (i) is immediate. For a proof of part (ii), see [Oxl11, Prop. 9.2.4]. □

##### Definition 2.22.

(Loops and coloops). Let *M* be a matroid on the ground set *E*. An element *e* ∈ *E* is a *loop* of *M* if {*e*} is a circuit, and a *coloop* of *M* if {*e*} is a cocircuit.

Equivalently, a coloop is an element that lies in no circuit, or in every basis. For a column matroid *M* (*A*), the loops are the indices of the zero columns of *A*, and by Proposition 2.21 the coloops are the indices at which every vector of ker *A* vanishes.

##### Definition 2.23.

(Series classes). Let *M* be a matroid on the ground set *E*. Two elements *e, f* ∈ *E* that are not coloops of *M* are *in series* if *e* = *f* or {*e, f* } is a cocircuit of *M* . This consitutes an equivalence relation on the non-coloops of *M*, and the equivalence classes are the *series classes* of *M* .

##### Example 2.24

(Uniform matroids and direct sums). The *uniform matroid U*_*a,b*_ is the matroid on *b* elements whose independent sets are the subsets of size at most *a*. Given matroids *M*_1_, *M*_2_ on disjoint ground sets *E*_1_, *E*_2_, their *direct sum M*_1_ ⊕ *M*_2_ is the matroid on *E*_1_ ⊔ *E*_2_ in which *T* is independent if and only if *T* ∩ *E*_*i*_ is independent in *M*_*i*_ for *i* = 1, 2. It is straightforward to show that the circuits (respectively cocircuits) of *M*_1_ ⊕ *M*_2_ are the circuits (respectively cocircuits) of *M*_1_ together with those of *M*_2_.

Finally, we record the orthogonality relation between circuits and cocircuits.

##### Lemma 2.25

([Oxl11, Prop. 2.1.23]). *For any circuit C and cocircuit D of a matroid with ground set E*, |*C* ∩ *D*|≠ 1.

### 2.2 A factorisation of the species-formation-rate function

We now introduce a matrix factorisation of the species-formation-rate function that we will use throughout this paper. This presentation differs from the one in Proposition 2.16 in that it factors through reaction space rather than complex space, and it discards the product-only complexes. (We note that while reaction space does appear in 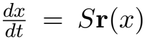, we want the rate constants of our kinetic system to be separated out of the nonlinear flux vector into a matrix.) This factorisation will allow us to produce a clear correspondence between the structural side and the computational side of our analysis of sparse equations; Section 2.3 makes these notions precise.

Let *N* be a CRN equipped with a complex factorisable kinetics with rate constants 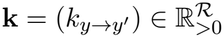.

#### Definition 2.26.

We define the rate constant matrix *K*_**k**_ : ℝ^*C*^ → ℝ ^*ℛ*^ by

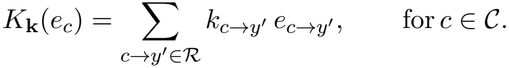

That is, the (*y* → *y*^*′*^, *c*) entry of 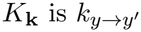 if *y* = *c*, and 0 otherwise.

#### Definition 2.27.

We define the reactant rate constant matrix 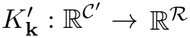 by deleting the columns of *K*_**k**_ indexed by product-only complexes, which are precisely its zero columns.

Since each row of 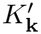 has exactly one nonzero entry, we immediately get the following facts.

#### Lemma 2.28

(i) *The column of* 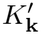 *indexed by c* ∈ *C*^*′*^ *has support ℛ*_*c*_, *and these sets are nonempty and pairwise disjoint*,

(ii) 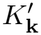 *has full column rank, that is the corresponding linear map is injective*,

(iii) im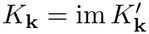.

Of note, the matrix 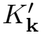 has a ‘staircase’ structure (after suitable rearrangement of rows), which we will find useful in our analysis. By Definition 2.10, the reaction flux vector is 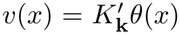; therefore, the species-formation-rate function factors through the chain

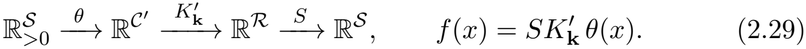

In the particular case of mass action kinetics, *θ* is the monomial map 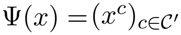, and (2.29) becomes 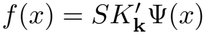.

Now, observe that *SK*_**k**_ = *Y A*_**k**_. We are particularly interested in the space ker(*Y A*_**k**_) = ker(*SK*_**k**_). This kernel is central to our work: its structure determines both the sparse steady-state equations of Section 3 and the structural results of Section 4. By letting *p* denote the number of product-only complexes, we have

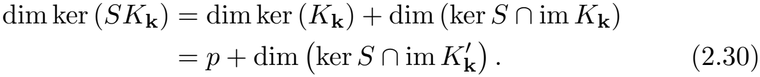

This leads us to the primary focus of this paper, the systematic study of the space ker *S* ∩ im 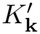.

### 2.3 Support matroids and staircase maps

We have seen how matroids are canonically built from matrices. It will be useful to also attach a matroid directly to a subspace, since some subspaces arising from CRNs, e.g. ker *S* ∩ im 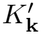, do not come with a preferred matrix presentation. We will also examine a particular transformation under which the matroids coming from a matrix or subspace are preserved, helping us bridge the structural and algorithmic aspects of determining the sparse steady state equations of a CRN.

#### Lemma 2.31

*Let U* ⊆ *V and suppose u* ∈ *U* \ {0} *has support that is minimal among the supports of nonzero vectors of U. Then u is the unique such vector with support* supp(*u*), *up to a nonzero scalar*.

*Proof*. If *u*_1_, *u*_2_ ∈ *U* both have the same minimal support and they are not scalar multiples of each other, then subtracting a suitable multiple of *u*_2_ from *u*_1_ produces a non-zero vector in *U* with support strictly smaller than that of *u*_1_, *u*_2_. □

The following lemma shows that the minimal supports of vectors in a subspace are the circuits of a certain matroid.

#### Lemma 2.32

*Let V be an n-dimensional vector space over* K *with a fixed basis ℬ, and let U* ⊆ *V be a subspace. The collection*

*D*(*U* ) = {supp(*u*) : *u* ∈ *U* \ {0} *and* supp(*u*) *is minimal*},

*is the set of circuits of a matroid on the ground set* {1, …, *n*}.

*Proof*. Let *A* be a matrix whose rows form a basis of *U*, and let *B* be a matrix whose rows form a basis of ker *A*, so that ker *B* = rowspan(*A*) = *U* .

By Proposition 2.21(i) the circuits of the column matroid *M* (*B*) are the minimal supports of nonzero vectors of ker *B* = *U*, which is D(*U* ).

#### Definition 2.33.

(Support matroid). For vector spaces *U* ⊆ *V* and a basis *ℬ* of *V* as above, we will call the the matroid on {1, …, *n*} with circuits D(*U* ) the *support matroid M*_*U,ℬ*_. When the basis is clear, we may simply write *M*_*U*_ .

We note some points from the proof of Lemma 2.32. First, *M*_*U*_ = *M* (*B*) for any matrix *B* with ker *B* = *U* ; in particular *M*_ker *A*_ = *M* (*A*) for any matrix *A*. Second, note that the proof is constructive; it gives a way of computing the circuits of *M*_*U,ℬ*_ as the circuits of an explicit column matroid.

Moreover, the support matroid depends on the chosen basis of *V*, and hence is not preserved by arbitrary linear automorphisms *ϕ* : *V* → *V* ; that is, *M*_*U,ℬ*_ and *M*_*ϕ*(*U* ),*ℬ*_ need not necessarily be equal. It is, however, preserved by any transformation which preserves supports coordinatewise. Here is a first, evident example.

#### Lemma 2.34

*If* Λ *is an invertible diagonal matrix then M*_Λ*U, ℬ*_ = *M*_*U, ℬ*_. *Proof*. For every *u* we have supp(Λ*u*) = supp(*u*), and *u* ↦ Λ*u* is a bijection *U* → Λ*U* .

We now consider how a support matroid transforms under a map between two different spaces, in the special case we need.

#### Definition 2.35.

(Staircase maps and blocks). Let *ϕ* : *V*_1_ → *V*_2_ be an injective linear map between spaces of dimensions *n* ≤ *m* with fixed bases *ℬ*_1_, *ℬ*_2_. We call *ϕ* a *staircase map* if every row of its matrix has exactly one nonzero entry. The name comes from the shape of the matrix after reordering *ℬ*_2_; for example,

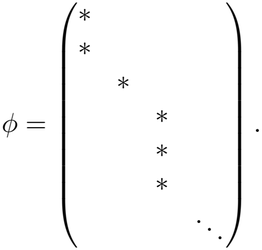

Equivalently, the columns of *ϕ* are nonzero and have pairwise disjoint supports which cover {1, …, *m*}. Let 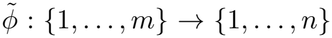 be the map sending *i* to the unique *j* with *ϕ*_*ij*_ ≠ 0, and let 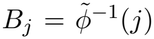. We call the sets 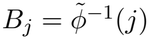 the *blocks* of *ϕ*. They partition 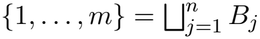 and are nonempty, since *ϕ* is injective.

**Proposition 2.36** (Correspondence proposition). *Let ϕ* : *V*_1_ → *V*_2_ *be a staircase map between vector spaces V*_1_, *V*_2_ *of dimensions n, m and fixed bases ℬ*_1_, *ℬ*_2_ *with blocks B*_1_, …, *B*_*n*_. *Let U* ⊆ *V*_1_ *be a subspace, and set* 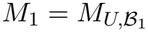 *and* 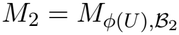. *Then*

i. *every circuit of M*_2_ *is a union of blocks;*
ii. *C* ⊆ {1, …, *n*} *is a circuit of M*_1_ *if and only if* 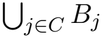 *is a circuit of M*_2_.

*Proof*. For every *u* = Σ_*j*_ *u*_*j*_*e*_*j*_ ∈ *U*, the vector *ϕ*(*u*) = Σ_*j*_ *u*_*j*_ *ϕ*(*e*_*j*_) is a linear combination of the columns of *ϕ*, and the column *ϕ*(*e*_*j*_) has support exactly *B*_*j*_. As the blocks are disjoint,

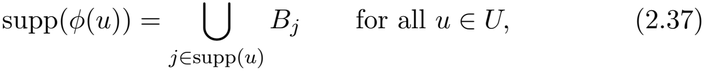

which gives (i). For (ii) we find easily, by (2.37), that for *u, u*^*′*^ ∈ *U* we have supp(*u*^*′*^) ⊆ supp(*u*) if and only if supp(*ϕ*(*u*^*′*^)) ⊆ supp(*ϕ*(*u*)). As *ϕ* is injective, minimal supports correspond to minimal supports. □

### 2.4 The two matroids of a chemical reaction network

In this short section, we apply the results of Section 2.3 to the reactant chain (2.29), and consider the extent to which any particular choice of reaction coefficients affects our theory.

#### Definition 2.38.

Let *N* = (*S, C, R*) be a CRN with reactant complex set *C*^*′*^. The *complex matroid* of N is 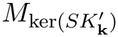, on the ground set *C*^*′*^, and the *reaction matroid* is 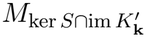, on the ground set *ℛ*; both are taken with respect to the standard bases.

We know that the complex matroid *M* 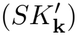 is the column matroid of 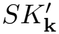. From Proposition 2.21, the circuits of this matroid are the minimal supports in ker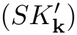 and its cocircuits are the minimal supports in rowspan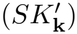 the two objects we interpret, respectively, as the indecomposable steady-state circulations of the network and as its sparse steady-state relations.

While both matroids depend on the specific rate vector **k** a priori, they are almost always (specifically, outside a subvariety of positive codimension) independent of the specific values of the rate constants. Matroid theory gives us the language to make this precise.

#### Proposition 2.39.

*For a CRN* (*S, C, ℛ*), *there is a closed subvariety V* ⊊ ℝ^*ℛ*^ *and a matroid M* ^gen^ *on C*^*′*^ *such that the complex matroid is isomorphic to M* ^gen^ *for every* **k** ∈ ℝ^*ℛ*^ \ *V* . *In particular, this holds for almost every* 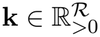, *that is it holds outside of a set of Lebesgue measure zero*.

*Proof*. Since the entries of the matrix 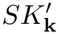 are linear in the entries of **k** = (*k*_*i*_), all its minors are polynomials in the rate constants *k*_*i*_. To define *M* ^gen^, we consider *T* ⊆ *C*^*′*^. If every |*T* | × |*T* | minor of the submatrix of 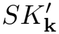 on the columns *T* is the zero polynomial, then those columns are dependent over ℝ for every **k** ∈ ℝ^*ℛ*^, and *T* is declared *generically dependent* in *M* ^gen^. Otherwise choose one minor *m*_*T*_ which is not the zero polynomial, and call *T generically independent*. (Note that the columns in *T* are independent over ℝ for every **k** with *m*_*T*_ (**k**)≠ 0.) We let *V* be the union of the vanishing loci over the finitely many generically independent *T* . Then *V* is the zero set of the nonzero single polynomial ∏_*T*_ *m*_*T*_, so *V* is a closed subvariety of ℝ^*ℛ*^ and is not the entire space ℝ^*ℛ*^ since a nonzero polynomial over an infinite field does not vanish identically. By established theory, *V* has Lebesgue measure zero (see [Mit20]).

It only remains to verify that *M* ^gen^ is indeed a matroid, with independent subsets of the ground set being the generically independent sets. For this we simply notice that the column matroid *M* 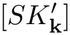 for any choice of **k** ∈ ℝ^*ℛ*^\ *V* is identical to the matroid *M* ^gen^. □

We come to the correspondence, which follows immediately from Proposition 2.36.

#### Theorem 2.40.

*The map* 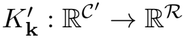*is an injective staircase map with blocks* 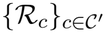, *and* 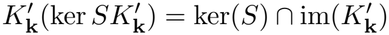. *Consequently*,

i. *every circuit of the reaction matroid is a union of blocks ℛ*_*c*_,
ii. *C* ⊆ *C*^*′*^ *is a circuit of the complex matroid if and only if ∪*_*c∈C*_ *ℛ*_*c*_ *is a circuit of the reaction matroid*.

*Proof*. To see that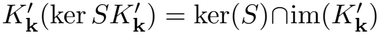, observe that for *w* ∈ ℝ^*ℛ*^ we have 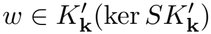 if and only if 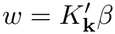 for some *β* with 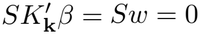 . Now apply Proposition 2.36 with 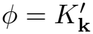 and 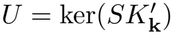. □

#### Example 2.41.

The matrix 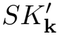 for the CRN in Example 2.5 is

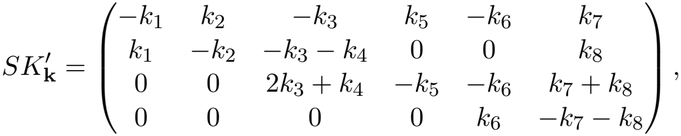

where the columns correspond to *C*^*′*^ = {*A, B, A* + *B*, 2*E, A* + *E, D*} and the rows to *S* = {*A, B, E, D*} in that order. The column matroid *M* of the CRN (i.e., the complex matroid) has both rank and corank 3 on the ground set *C*^*′*^. The reaction matroid has the same corank and is on the ground set {1, …, 8} of reactions. The circuits of *M* are

{*A, B*}, {*A, A*+*B*, 2*E*}, {*B, A*+*B*, 2*E*}, {*A, A*+*E, D*}, {*B, A*+*E, D*}, {*A*+*B*, 2*E, A*+*E, D*}.

By Theorem 2.40 these circuits are in bijection with the circuits of the reaction matroid. For instance the complex circuit {*A, A* + *E, D*} gives the reaction circuit {1, 6, 7, 8}, exactly those reactions having *A, A* + *E, D* as sources.

Theorem 2.40 holds for every 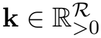, and the blocks R_*c*_ depend only on the network. This implies that although the two matroids themselves can change at special values of **k**, the correspondence *C* ↦ ⋃_*c* ∈*C*_ *ℛ*_*c*_ between circuits of the complex and reaction matroids is the same for all **k**.

## 3 Cocircuits and sparse steady-state equations

Let *N* = (*S, C, ℛ*) be a CRN with a complex factorisable kinetics (such as mass action). Using the factorisation for the species-formation-rate function in (2.29), the steady-state equations are 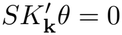, where 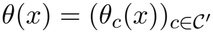 is the factor map and 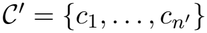 is the set of reactant complexes.

We note that the steady-state equations are linear in *θ*, and the entries of 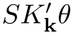 may be viewed as linear forms in the polynomial ring 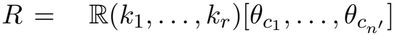, where each 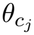 is treated as an indeterminate. The vector equation 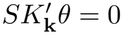 gives *m* = |*S*| linear equations *f*_1_ = 0, …, *f*_*m*_ = 0, where the coefficients of *f*_*i*_ are the entries of the *i*th row of 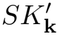.

In many real-life examples of CRNs, especially those coming from biology, the equations *f*_*i*_ might have many terms that would not immediately reveal the direct relationship between the kinetics terms *θ*_*c*_. It often happens that we can get equations with far fewer terms by taking suitable linear combinations of the *f*_*i*_. In the literature, for a mass action system, any ℝ-linear or ℝ(*k*_1_, …, *k*_*r*_)-linear combinations of the *f*_*i*_ are called *Type 1 Complex Linear Invariants* (see for example [Dic16] and [Kar+12]). Such invariants are most useful when they have few terms, and especially when they are binomials.

In our work we are interested in finding such complex linear invariants, not just for mass action systems, but for CRNs equipped with more general kinetics. Of course for some complex factorisable kinetics (for example Michaelis–Menten), the species-formation-rate function might no longer be polynomial in the species concentrations, but the *f*_*i*_ are still linear forms in the kinetics terms *θ*_*c*_. We are therefore interested in those ℝ(*k*_1_, …, *k*_*r*_)-linear combinations of *f*_*i*_ that have as few terms as possible, as they reveal more direct relationships among the kinetic terms. It is convenient to work with the ideal that such linear combinations generate since it extends to the usual steady-state ideal under mass action assumption. This motivates us to make the following definition.

### Definition 3.1.

With the above notation, we call the ideal *I* = (*f*_1_, …, *f*_*m*_) of the ring 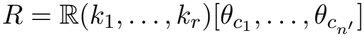 the *flux steady-state ideal*. When the factor map is polynomial (such as in mass action kinetics), there is a ring homomorphism φ : *R* → ℝ(*k*_1_, …, *k*_*r*_)[*x*_1_, …, *x*_*m*_] sending 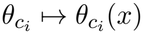. The extension *I*_ss_ of *I* in ℝ(*k*_1_, …, *k*_*r*_)[*x*_1_, …, *x*_*m*_] is called the *steady-state ideal*.

One of our goals is to find generators for *I* (in the row span of K) that are as sparse as possible, since such polynomials describe steady-state relations among small sets of complexes. In the rest of this section, K will denote an arbitrary field. The main examples for K to have in mind are the reals R and the field of rational functions ℝ(*k*_1_, …, *k*_*r*_) in the rate constants.

### Definition 3.2.

(Sparse polynomials). Let 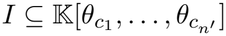 be a set. The support of a non-zero polynomial *g* ∈ *I* is the set of all monomials appearing in *g* with a non-zero coefficient. We say that a non-zero polynomial *g* ∈ *I* is *sparse* in *I* if there is no non-zero *h* ∈ *I* whose support is strictly contained in the support of *g*. When *I* is an ideal, a *sparse generating set* for *I* is a set of polynomials sparse in *I* that generate the ideal.

The next lemma shows that sparse generating sets always exist.

### Lemma 3.3

*Let* 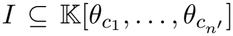 *be an ideal. Every polynomial in I can be written as a finite sum of sparse polynomials in I. In particular, I has a sparse generating set. Moreover, if I is generated by linear forms f*_1_, …, *f*_*m*_, *then a sparse generating set for I can be chosen in the* K*-span of* {*f*_1_, …, *f*_*m*_}.

*Proof*. Let *A* ⊆ *I* be the set of polynomials that cannot be expressed as a finite sum of sparse polynomials. Assume *A*≠ ∅. Take a nonzero polynomial *g* ∈ *A* whose support is minimal among all nonzero polynomials in A. By assumption *g* is not sparse in *I*, thus there is a polynomial *g*_1_ ∈ *I* with support strictly contained in that of *g*. Since *g* and *g*_1_ must share a monomial, by replacing *g*_1_ with a suitable scalar multiple, we may assume the coefficient of this shared monomial is equal in both *g* and *g*_1_. Letting *g*_2_ = *g* − *g*_1_ ∈ *I*, we obtain that *g* = *g*_1_ + *g*_2_ and *g*_1_, *g*_2_ ∈ *I* have supports strictly contained in the support of *g*. By minimality of the support of *g* in *A*, we have *g*_1_, *g*_2_ ∉ *A*; that is, both *g*_1_, *g*_2_ can be expressed as finite sums of sparse polynomials and so can *g* = *g*_1_ + *g*_2_, a contradiction. This shows the set of sparse polynomials in *I* spans *I* as a vector space over K. In particular, this set is a sparse generating set.

If *I* = ⟨*f*_1_, …, *f*_*m*_⟩ is generated by linear forms, then the K-vector space of elements of *I* having degree at most 1 is just the K-span of {*f*_1_, …, *f*_*m*_}. By the above argument, this K-span will contain a basis *ℬ* of linear polynomials sparse in span(*f*_1_, …, *f*_*m*_). The basis *ℬ* then is also sparse in *I*; indeed, if a nonzero *h* ∈ *I* has support strictly contained in the support of some *g* ∈ *ℬ*, then every monomial of *h* is a monomial of *g*, implying *h* ∈ span_K_(*f*_1_, …, *f*_*m*_) and contradicting the sparsity of *g* in that span. Moreover, *ℬ* generates *I* as an ideal. □

**Remark 3.4**. Since 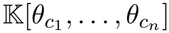 is noetherian, any generating set of an ideal *I* contains a finite generating set. This means a finite number of sparse polynomials will generate *I*.

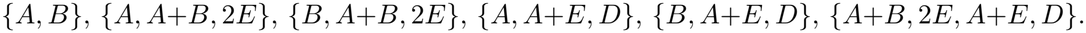

**Remark 3.5**. When *N* is equipped with mass action kinetics, each 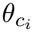 is a monomial 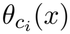 in the species concentration variables *x* = (*x*_*j*_). It is not necessarily true that a polynomial 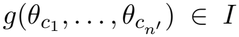 sparse in the flux steady-state ideal 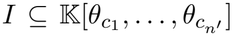 remains sparse when viewed as a polynomial 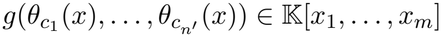 in the steady-state ideal *I*_ss_. For example, the network

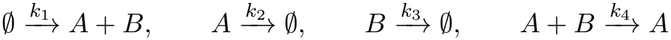

has flux steady-state ideal *I* = (*f*_*A*_, *f*_*B*_), where *f*_*A*_ = *k*_1_*θ*_0_ − *k*_2_*θ*_*A*_ and *f*_*B*_ = *k*_1_*θ*_0_ − *k*_3_*θ*_*B*_ − *k*_4_*θ*_*A*+*B*_. It is straightforward to show, using the proof of Lemma 3.3, that both *f*_*A*_ and *f*_*B*_ are sparse in *I*. However, *I*_ss_ contains *x*_*B*_φ(*f*_*A*_) = *k*_1_*x*_*B*_ − *k*_2_*x*_*A*_*x*_*B*_, whose support is strictly contained in that of φ(*f*_*B*_) = *k*_1_ − *k*_3_*x*_*B*_ − *k*_4_*x*_*A*_*x*_*B*_, hence φ(*f*_*B*_) is not sparse in *I*_ss_.

### Proposition 3.6.

*Let N* = (*S, C, ℛ*) *be a CRN with a complex factorisable kinetics and flux steady-state ideal* 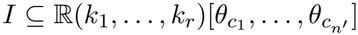 *generated by the the entries f*_1_, …, *f*_*m*_ *of* 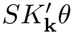 *where* 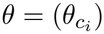 *is the factor map. The cocircuits of the complex matroid of* N *are exactly the minimal supports of sparse polynomials in the* ℝ(*k*_1_, …, *k*_*r*_)*-span of* {*f*_1_, …, *f*_*m*_}.

*Proof*. Vectors in the row span of the matrix 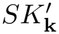 give the coefficients of the monomials appearing in the polynomials of the linear span of {*f*_1_, …, *f*_*m*_} and by Proposition 2.21, the cocircuits of the complex matroid 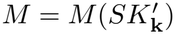 are the minimal supports of vectors in the row span of 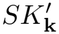. □

### Example 3.7.

The complex matroid in Example 2.41 has six cocircuits:

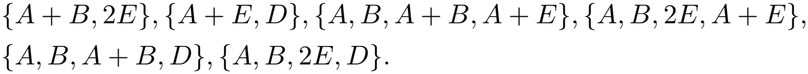

We quickly see that there are two sparse binomials and four sparse polynomials with 4 terms. This network has no sparse trinomials.

We may quickly compute the sparse polynomial corresponding to a cocircuit Γ in the following way. Order the columns of 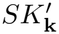 so that the columns indexed by Γ are moved to the end of the matrix. After row reducing this new matrix, the row with non-zero entries at the columns indexed by Γ gives the coefficients of the sparse polynomials. For instance the cocircuit Γ = {*A* + *B*, 2*E*} results in the binomial 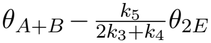 in the flux steady state ideal. If the network is equipped with mass-action kinetics, the resulting binomial is 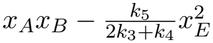.

It is of interest to know when the steady-state ideal can be generated by binomials (that is, polynomials having *at most* two terms). We may use the explicit and combinatorial tools of toric geometry to study varieties generated by binomials. In particular, such varieties admit monomial parametrisations.

A result of Eisenbud and Sturmfels [ES96, Proposition 1] states that an ideal is generated by binomials if and only if the reduced Gröbner basis with respect to any monomial ordering consists of binomials. Since in large CRNs, computing the reduced Gröbner basis can be very time-consuming, we would like to find computationally cheap criteria for binomiality, ideally in terms of structural properties of the network. Note that if the flux steady state ideal *I* is generated by binomials then so is *I*_ss_, but the converse is not necessarily true.

A necessary and sufficient condition for when we can obtain binomial generators via linear operations on the rate equations is laid out in [CK15, Proposition 2.2]. Here we reprove the result as a Corollary of the following theorem on matroids. Our proof is different from the one in loc. cit. in that our argument is purely matroid-theoretic and does not assume a priori that the matroid in question is representable (that is, it does not assume the matroid is the column matroid of some matrix). This emphasises that the conclusions are inherently coming from the structure of the network rather than the specific values of the reaction rate constants.

### Lemma 3.8

*Let M be a matroid on the non-empty ground set E. The following statements are equivalent*.

i. *The circuits of M are pairwise disjoint*.
ii. *M is the direct sum of matroids M* = ⨁_*i*_ *M*_*i*_ *where each matroid M*_*i*_ *is either isomorphic to a uniform matroid* 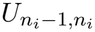*with n*_*i*_ ≥ 1 *or to a coloop U*_1,1_.
iii. *Each cocircuit of M has size at most 2*.

*Proof*. (i) ⇔ (ii): Let *C*_1_, …, *C*_*p*_ be the pairwise disjoint circuits of *M* and let 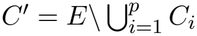 be the elements not in any circuit. Let 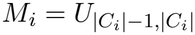 be the uniform matroid on the ground set *C*_*i*_ and for each *c* ∈ *C*^*′*^ consider a copy of the coloop matroid 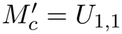 on {*c*}. The matroid *M*_*i*_ has a single circuit which is *C*_*i*_ and 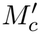 has no circuits. By Example 2.24, the matroid 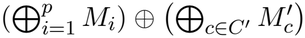 has circuits *C*_1_, …, *C*_*p*_ and hence must be equal to the matroid *M* since a matroid is uniquely determined by its circuits. This shows the equivalence of (i) and (ii).

(ii) ⇔ (iii): For *n* ≥ 2, the uniform matroid *U*_*n−*1,*n*_ has only cocircuits of size 2, the loop *U*_0,1_ has no cocircuits, and the coloop *U*_1,1_ has a single cocircuit of size 1, hence by Example 2.24 their direct sum will satisfy (iii).

Conversely, assume the cocircuits of *M*, and hence the circuits of the dual *M*^*\**^, have size at most 2. An element *e* ∈ *E* is a loop of *M*^*\**^ if {*e*} is a circuit of *M*^*\**^. Define a relation ∼ on the set of non-loops of *M*^*\**^ by declaring *e* ∼ *f* whenever *e* = *f* or {*e, f* } is a circuit of *M*^*\**^. It is easy to check that this is an equivalence relation: reflexivity and symmetry are immediate, and transitivity is proven using the circuit elimination axiom.

Let *E*_1_, …, *E*_*k*_ be the equivalence classes, and *f*_1_, …, *f*_*m*_ be the loops of *M*^*\**^, so that {*E*_1_, …, *E*_*k*_, {*f*_1_}, …, {*f*_*m*_}} is a well-defined partition of the ground set *E*. Every circuit of *M*^*\**^ then is contained within a single element of this partition. As such, the matroid

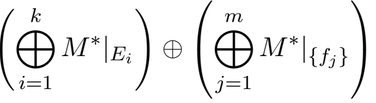

has both the same ground set and the same circuits as *M*^*\**^, and therefore is in fact *M*^*\**^.

Since any two distinct elements of *E*_*i*_ are equivalent, every 2-element subset of *E*_*i*_ is a circuit of 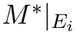 and every singleton is independent; thus 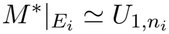 and 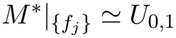, where *n*_*i*_ = |*E*_*i*_|. Dualising,

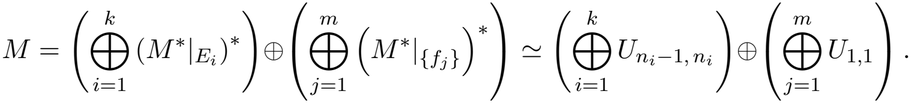

### Corollary 3.9.

*Let N* = (*S, C, ℛ*) *be a CRN with complex factorisable kinetics having* 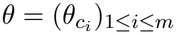 *as the factor map. The following statements are equivalent:*

i. *The complex matroid of N has pairwise disjoint circuits*.
ii. *The reaction matroid of N has pairwise disjoint circuits*.
iii. *The flux steady-state ideal* 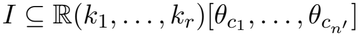 *generated by the entries f*_1_, …, *f*_*m*_ *of* 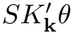 *has a generating set of binomials in the* ℝ(*k*_1_, …, *k*_*r*_)*-span of the f*_*i*_.

*The reduced row echelon form of the matrix* 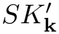 *has at most two non-zero entries in each row*.

*Furthermore, if N is equipped with mass action kinetics, the above conditions are equivalent to the steady-state ideal I*_ss_ *having a set of binomial generators in the* ℝ(*k*_1_, …, *k*_*r*_)*-span of the entries of* 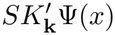 *where* Ψ(*x*) *is the monomial map in the species concentration variables x* = (*x*_*i*_).

*Proof*. (i) ⇔ (ii): The correspondence between the circuits of the complex and reaction matroids in Theorem 2.40 implies that the circuits of one matroid are pairwise disjoint if and only if the same is true for the circuits of the other matroid.

(i) ⇒ (iii): Having disjoint circuits implies all cocircuits are of size at most two (by Lemma 3.8). By Proposition 3.6 these cocircuits give binomials in the linear span of the rate equations. Now use Lemma 3.3.

(iii) ⇔ (iv): Statement (iii) is equivalent to the fact that the matrix 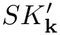 is row-equivalent to a matrix with at most two non-zero entries in each row. Using a simple linear algebra argument one can show this is equivalent to the reduced row echelon form having this property.

(iv) ⇒ (i): The result of [CK15, Prop. 2.2] implies that (iv) is equivalent to the complex matroid being a direct sum of uniform matroids and coloops. Using Lemma 3.8, we then have that *N* has disjoint circuits.

Finally, we observe that the substitution *θ*_*c*_ ↦ *x*^*c*^ maps binomials to binomials, and maps a generating set of *I* to a generating set of *I*_ss_. □

**Remark 3.10**. The above corollary gives a necessary and sufficient condition on the structure of the complex matroid for the network to have an ideal with binomial generators in the linear span of rate equations. Condition (iv) is a quick computational check to test this structural property of the matroid. Note that this corollary holds for any complex factorisable kinetics, not just mass action, stating when binomials relating kinetic terms are enough to describe the steady-state locus.

From the above result, we immediately obtain the following additional characterisation.

### Corollary 3.11.

*Consider a complex-factorisable CRN N* = (*S, C, ℛ*) *with flux steady-state ideal I. Let V be the* ℝ(*k*_1_, …, *k*_*r*_)*-span of the entries f*_1_, …, *f*_*m*_ *of* 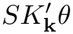. *Then I has a generating set of binomials contained in V if and only if each sparse polynomial in V is a binomial*.

*Proof*. Assume *I* has a generating set of binomials contained in *V* . By Corollary 3.9, the circuits of the complex matroid of N are pairwise disjoint, so by Lemma 3.8 each cocircuit has size at most two. Conversely, from the proof of Lemma 3.3, we know that the sparse polynomials of *V* span *V* ; hence, if they are all binomials, they form a binomial generating set for *I* contained in *V* .

## 4 Circuits and structural properties of networks

In this section, we exploit the matroid-theoretic machinery we have developed in the previous sections to study structural properties of CRNs.

In Proposition 3.6 we saw that cocircuits of the complex matroid readily give the sparse polynomials in the flux steady-state ideal. However, it is the circuits of this matroid that reveal how the sparse polynomials of the CRN are structured. The reaction matroid and its close connection to the complex matroid, as described by the special isomorphism between the subspaces ker 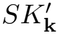 and ker *S* ∩ im 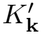 in Theorem 2.40, provide helpful tools to understand the circuits of both matroids in relation to the deficiency of the network. To understand the connection to deficiency, we make the following definition.

### Definition 4.1.

(Stoichiometric cycle). A *stoichiometric cycle* (or simply a *cycle*) of a CRN (S, C, R) is a vector in the kernel of the stoichiometry map *S* : ℝ^*ℛ*^ → ℝ^*S*^ . We say a stoichiometric cycle is a *graph cycle* if it is in the kernel of the incidence map *I* : ℝ^*ℛ*^ → ℝ^*C*^ and is a *deficiency cycle* otherwise.

The reason for the term deficiency cycle is that a vector in the kernel of *S* = *Y I* but not in ker *I* will be in the subspace ker *Y* ∩ im *I*. The deficiency of the network is precisely the dimension of this subspace (see Lemma 2.6).

The subspace ker *S* ∩ im 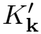 of a network (underlying the reaction matroid) then is the subspace of all cycles that are in the image of the reactant complex map 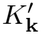. The following proposition gives a first look into what the circuits of the complex and reaction matroids are.

### Proposition 4.2.

*Let* N *be a CRN of deficiency δ*.

i. *If δ* = 0, *then the circuits of the complex (respectively reaction) matroid of N are disjoint and are exactly the complexes (respectively reactions) in the non-trivial terminal strong linkage classes, or TSLCs, of N* .
ii. *Let δ be arbitrary and ℒ be a non-trivial terminal strong linkage class of N* . *If no deficiency cycles of N are contained in ℒ then the complexes (respectively reactions) of ℒ form a circuit of the complex (respectively reaction) matroid of N* .
iii. *The corank r*(*M*^*\**^) *of the complex (or reaction) matroid M of the network N satisfies*

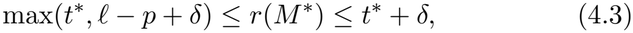 *where t*^*\**^ *is the number of non-trivial TSLCs, p* = |*C*| −|*C*^*′*^| *is the number of product-only complexes, and ℓ is the number of linkage classes of the network*. *In particular, if there is one TSLC per linkage class, then r*(*M*^*\**^) =*t*^*\**^ + *δ*.

*Proof*. Through the correspondence proposition (Proposition 2.36), it is enough to prove the statements for the complex matroid.

Part (i): Let *t* denote the number of TSLCs of *N*. Standard results in chemical reaction network theory (see [Fei19, Lemma 16.3.1 and Theorem 16.4.2]) state that the kernel of *SK*_**k**_ = *Y A*_**k**_ has vectors {*b*_1_, …, *b*_*t*_} supported exactly on the TSLCs of *N*; and furthermore, when *δ* = 0, the *b*_*i*_ give a basis for this kernel.

Since 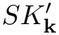 is obtained from *SK*_**k**_ by removing the columns corresponding to the product-only complexes (that is, the trivial TSLCs), we have that when *δ* = 0, the subspace ker 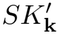 has a basis supported on the non-trivial TSLCs. The supports of these basis vectors are then disjoint, giving all the circuits of the complex matroid 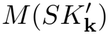 of *N*. Indeed, any circuit 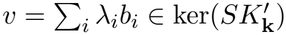 will have to coincide precisely with *λ*_*i*_*b*_*i*_ for some *i*, showing that each *b*_*i*_ is a circuit, and *v* can only be a nontrivial circuit if all but one *λ*_*i*_ is zero.

Part (ii): By the same argument as in part (i), ker 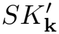 has a vector supported on *ℒ*. We need to show that the support of this vector is then minimal among vectors in ker 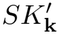. Suppose this is not the case and there is a vector *a* ∈ ker 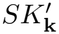 with strictly smaller support. Let *b* ∈ ker 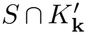 be the image of the vector *a* under the map 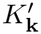. Since the support of *b* consists of the reactions whose reactant complex lies in supp(*a*), it is non-empty and strictly contained in the set of reactions of *ℒ*.

Let *N*_*ℒ*_ be the reaction subnetwork given by *ℒ* and take *b*^*′*^ to be the vector obtained from *b* by deleting the entries corresponding to the reactions outside *ℒ*. Now, let 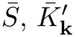 respectively denote the stoichiometric and reactant rate constant matrices of *N*_*ℒ*_. Since 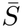 consists, up to zero rows, of the columns of *S* indexed by the reactions of *ℒ*, we have 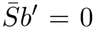. Similarly, 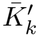 is the submatrix of 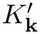 with rows indexed by reactions of *ℒ* and columns indexed by complexes of *ℒ*, so 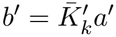, where *a*^*′*^ is the restriction of *a* to *ℒ*. Thus *b*^*′*^ is a non-zero vector in ker 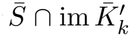, and its support, which is a strict subset of the set of reactions of *ℒ*, contains a circuit of the reaction matroid of *N*_*ℒ*_.

However, by assumption, *N*_*ℒ*_ has deficiency zero consisting of one non-trivial terminal strong linkage class *ℒ*, and by part (i), the set of reactions in *ℒ* gives the only circuit of the reaction matroid of *N*_*ℒ*_.

part (iii): We know *r*(*M*^*\**^) = dim ker 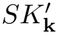. A standard inequality in chemical reaction network theory (see for instance [Fei19, Prop. 16.B.9]) states that

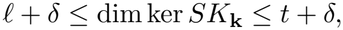

where *t* is the number of TSLCs. Since the matrix 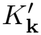 is obtained by removing the zero columns of *K*_**k**_ (corresponding to product-only complexes) and *t*^*\**^ = *t* − *p*, we have

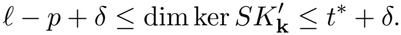

It remains to show *t*^*\**^ ≤ dim ker 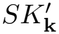 . Per the above, ker 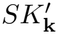 has vectors *b*_*i*_ supported precisely on the non-trivial terminal strong linkage classes. Since these have disjoint support, they are linearly independent, giving the desired inequality (4.3). The final statement quickly follows from *ℓ* − *p* = *t* − *p* = *t*^*\**^ and (4.3). □

Having the matroid-theoretic framework allows us to obtain structural results on CRNs. For instance, we easily obtain the following, which in the case of mass-action kinetics, recovers a well-known fact [Pér+12].

### Corollary 4.4.

*Let* N *be a deficiency-zero CRN with complex factorisable kinetics. Then the flux steady-state ideal of N has a generating set of binomials contained in the span of the steady-state equations. In particular, when N has mass action kinetics, I*_ss_ *is a binomial ideal*.

*Proof*. The generic complex matroid from Proposition 2.39 is the complex matroid over ℝ(*k*_1_, …, *k*_*r*_) of Corollary 3.9. Since Proposition 4.2 holds for every positive *k*, it also holds for the generic complex matroid. By Proposition 4.2 part (i), the circuits of the complex matroid are disjoint (see Figure 1a) and by Corollary 3.9, having disjoint circuits implies the network has a binomial flux steady-state ideal. The last statement follows immediately. □

**Figure 1:**
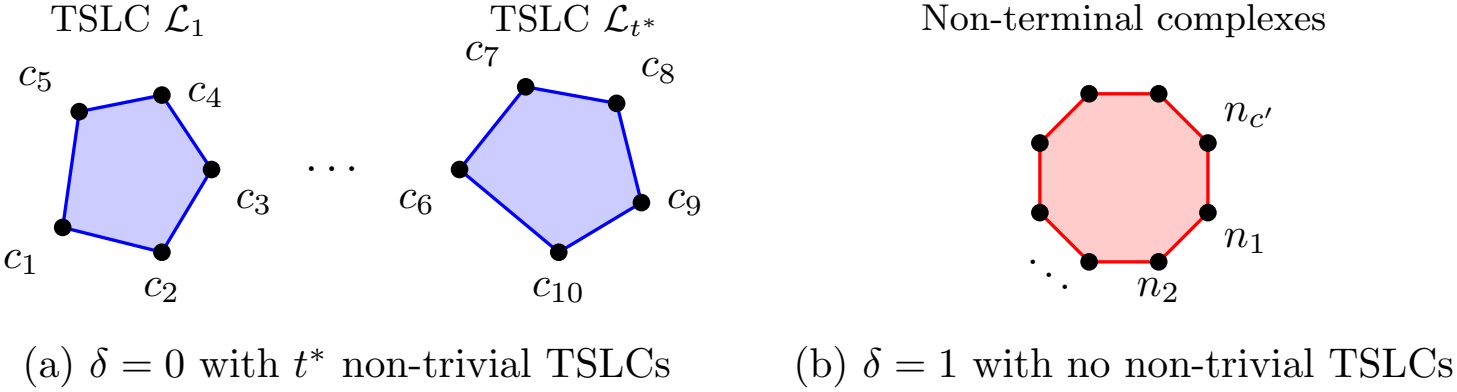
The overlapping patterns of circuits for the complex matroid in Corollary 4.4 (on the left) and Corollary 4.5 (on the right)

We can go further and give a generalisation to deficiency-one networks.

### Corollary 4.5.

*Let N be a deficiency-one CRN admitting a positive steady-state with no non-trivial terminal strong linkage classes. Then N has a binomial flux steady-state ideal*. □

*Proof*. Let *M* be the complex matroid of N. By Proposition 4.2 part (iii), we have dim ker 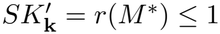. Since the network has a positive steady state, we must have dim ker 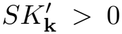 and hence dim ker 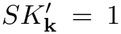. We conclude that *M* has only one circuit, the set of all non-terminal complexes (which is the support of a basis vector for ker 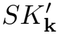, see Figure 1b). By Corollary 3.9, the flux steady state ideal of N is binomial.

### Example 4.6.

Non-trivial terminal strong linkage classes and deficiency both centrally contribute to the corank of the complex (or reaction) matroid, as inequality (4.3) shows; in particular, a non-trivial terminal strong linkage class and a unit of deficiency can play interchangeable roles. For example, the maximum number of terms in sparse steady-state polynomials in a deficiency-two network with no non-trivial TSLCs could be the same as a deficiency-one network with one non-trivial TSLC. In particular, the condition of having no non-trivial TSLCs in Corollary 4.5 cannot be removed. For instance, in the deficiency-1 network

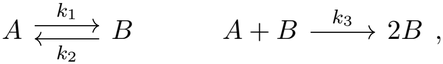

the flux steady state ideal is generated by the single trinomial *k*_1_*θ*_*A*_ − *k*_2_*θ*_*B*_ + *k*_3_*θ*_*A*+*B*_ .

The previous two corollaries inherently use a collection of circuits of the complex matroid that are the supports of a set of basis vectors for the subspace ker 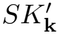 depicted in Figure 1. The following definition formalises this notion.

### Definition 4.7.

Let *M* (*A*) be the column matroid of a matrix *A*. We say a set of circuits *C*_1_, …, *C*_*d*_ of *M* (*A*) is a set of basis circuits for *M* (*A*) if there is a basis {*u*_1_, …, *u*_*d*_} for ker *A* such that *C*_*i*_ = supp(*u*_*i*_).

It is a standard fact that sets of basis circuits always exist. If *B* is a basis of *M* (*A*), then for each *e* ∉ *B* the set *B* ∪ {*e*} contains a unique circuit *C*(*e, B*), called the *fundamental circuit* of *e* with respect to *B*. The collection of fundamental circuits for any given basis of *M* (*A*) is a set of basis circuits for the column matroid of *A*.

Using a set of basis circuits we may obtain an upper bound on the number of terms that sparse polynomials can have in the flux steady state ideal. This in turn will generalise both Corollaries 4.4 and 4.5. To state the result, we need the concept of the incidence graph *G*_*ℬ*_ of a set of basis circuits *ℬ*. The vertices of G_*ℬ*_ are sets in *ℬ* and there is an edge between two sets *C*_1_, *C*_2_ ∈ *ℬ* if *C*_1_ ∩ *C*_2_≠ ∅. See Figure 2 for an example.

**Figure 2:**
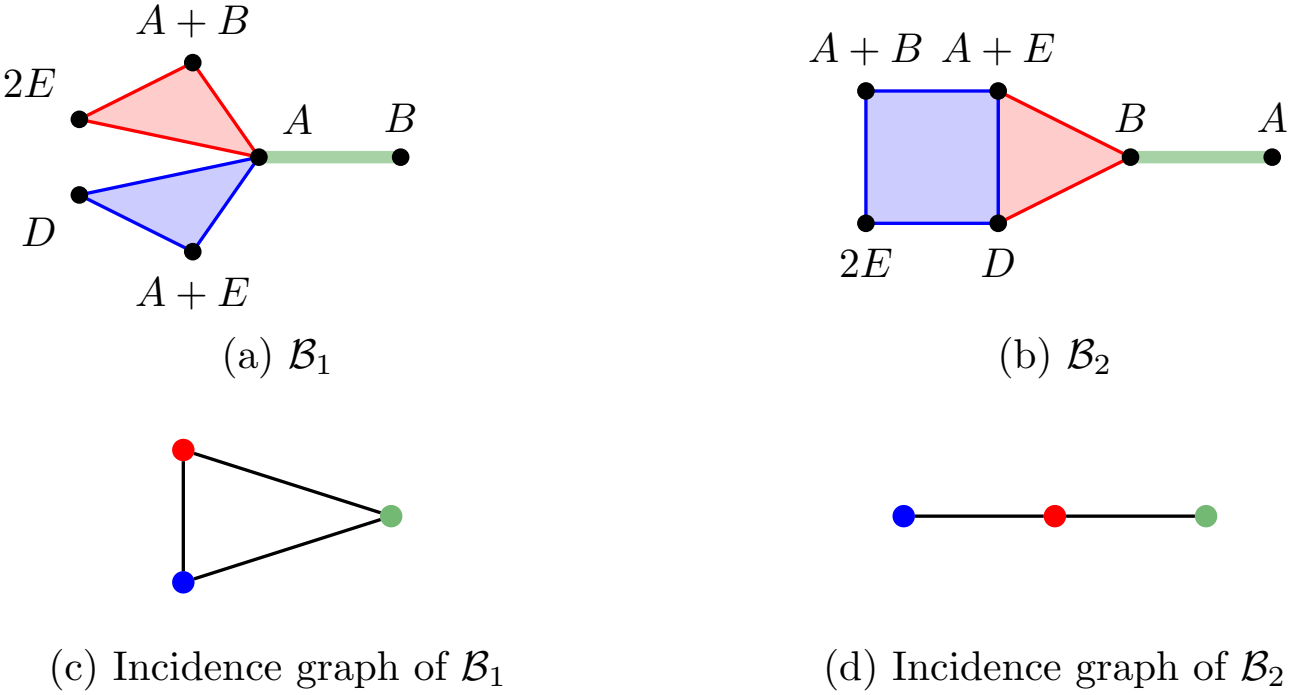
The overlapping pattern for two sets of basis circuits in Example 4.11, together with their incidence graphs. Any two complexes in exactly one circuit are related via a binomial.

### Theorem 4.8.

*Let N be a CRN with complex factorisable kinetics, and complex (or reaction) matroid M. Let ℬ* = 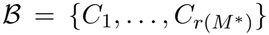 *be a set of basis circuits for M. Then the flux steady-state ideal of N has a sparse generating set consisting of polynomials with at most d* + 1 *terms, where d is the maximum number of vertices in a connected component of the incidence graph of ℬ*.

*In particular, a deficiency-δ complex factorisable CRN has a sparse generating set consisting of polynomials with at most δ* + *t*^*\**^ + 1 *terms where t*^*\**^ *is the number of non-trivial TSLCs*.

*Proof*. By Proposition 2.36 we may assume *M* is the complex matroid of *N*. It suffices to show that the cocircuits of *M*, or equivalently the circuits of *M*^*\**^, have size at most *d* + 1 since by Proposition 3.6, the supports of the sparse polynomials in the flux steady-state ideal are the cocircuits of *M* .

First assume that G_*B*_ is connected, so that *d* = *r*(*M*^*\**^). A circuit of *M*^*\**^ is a minimal dependent set, so removing any one of its elements leaves an independent set, which has at most *r*(*M*^*\**^) elements; hence every circuit of *M*^*\**^ has at most *r*(*M*^*\**^) + 1 elements.

Let *A* be the *r*(*M*^*\**^) ×|C^*′*^| matrix whose rows 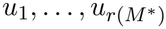 form a basis of ker 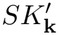 with supp(*u*_*i*_) = *C*_*i*_. We have *M* (*A*) = *M*^*\**^. Assume that *G*_*ℬ*_ has *ℓ* connected components with vertex sets Γ_1_, … Γ_*ℓ*_. Then after a suitable reordering of the columns, *A* consists of zero columns and a block diagonal part

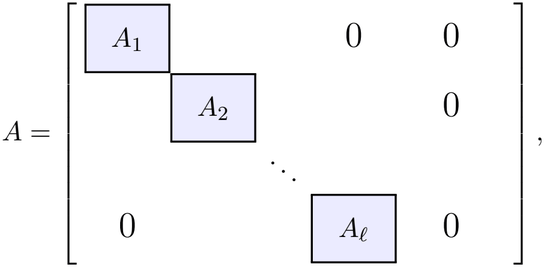

where the set of column indices of *A* for *A*_*j*_ correspond to the union 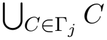. Hence *M*^*\**^ = *M* (*A*) is the direct sum of the matroids *M* (*A*_*j*_) and one loop for each zero column, so by Example 2.24 every circuit of *M*^*\**^ is either a loop or a circuit of some *M* (*A*_*j*_).

The rows of *A*_*j*_ are linearly independent, so *M* (*A*_*j*_) has rank |Γ_*j*_| ≤ *d*, and therefore the circuits of *M* (*A*) have at most *d* + 1 elements. The last statement follows by using the inequality *r*(*M*^*\**^) ≤ *t*^*\**^ + *δ* in (4.3).

The next corollary is an immediate consequence of the above theorem.

### Corollary 4.9.

*Let N be a complex factorisable CRN with flux steady-state ideal I and deficiency δ. In each of the following cases the ideal I can be generated by sparse polynomials having at most 3 terms:*

i. *if δ* = 2 *and* N *has no non-trivial TSLCs or*,
ii. *If δ* = 1 *and* N *has exactly 1 non-trivial TSLC*.

Even when the flux steady-state ideal is not generated by binomials, there may be many binomials in the ideal. The next theorem describes one way of obtaining some of these binomials.

### Theorem 4.10.

*Let N* = (*S, C, ℛ*) *be a CRN with complex matroid M and let* {*C*_1_, …, *C*_*d*_} *be a set of basis circuits of M. If two reactant complexes c*_1_, *c*_2_ ∈ *C*^*′*^ *are present in exactly one of the C*_*i*_, *then c*_1_, *c*_2_ *is a cocircuit of M, that is the flux steady state ideal of N contains a binomial involving* 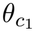 *and* 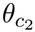 .

*Proof*. Let *u*_1_, …, *u*_*d*_ be a basis for ker 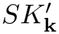 such that supp(*u*_*i*_) = *C*_*i*_ and let *A* be the matrix with *u*_*i*_ as rows. We then have rowspan 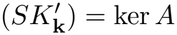. The columns of *A* correspond to reactant complexes and by assumption the columns *c*_1_, *c*_2_ of *A* have non-zero entries only in one row. Let these non-zero entries be *α* and *β* respectively. Then the vector 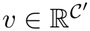 with *β* in position *c*_1_ and −*α* in position *c*_2_ and zero elsewhere will be in ker *A*. This shows 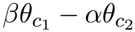 is in the flux steady-state ideal. Moreover, since the columns of *A* indexed by *c*_1_ and *c*_2_ are non-zero, no non-zero vector of ker *A* has support {*c*_1_} or {*c*_2_}; thus {*c*_1_, *c*_2_} is a minimal support in rowspan 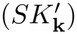. □

### Example 4.11.

In Example 2.5, the complex matroid has corank *t*^*\**^ + *δ* = 1 + 2 = 3 due to the fact that there is exactly one TSLC per linkage class (see Proposition 4.2 part (iii)), hence a set of basis circuits for the complex matroid has size 3. Two such sets of basis circuits are

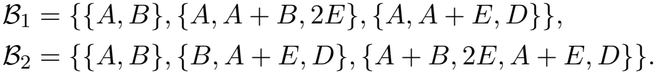

In light of Theorem 4.10, it is helpful to use diagrams that show how the circuits in a set of basis circuits overlap. For a set of basis circuits *ℬ*, such a diagram is made by drawing a polygon (or a closed curve) for each circuit *C* with the complexes of *C* annotated on it. One can then visually see the overlapping pattern of circuits in *ℬ*. See Figure 2 for the diagrams of *ℬ*_1_ and *ℬ*_2_.

Using Figure 2a and Theorem 4.10, we see that *A*+*B* and 2*E* are related via a binomial in the linear span of rate equations (which we computed in Example 3.7). The same is also true for complexes *A* + *E* and *D*. The complete picture of sparse binomials in the linear span of rate equations is given by the series classes of the complex matroid

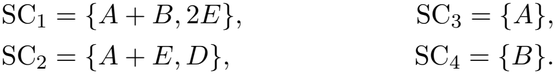

Every pair of complexes in a series class are related via a sparse binomial in the linear span of rate equations.

We note that the four series classes in Example 4.11 can be read off from the diagrams in Figure 2. These are exactly those subsets of reactant complexes present exclusively in one of the circuits within a set of basis circuits. This is no coincidence, as the next proposition shows.

### Proposition 4.12.

*Let M be a column matroid with a set of basis circuits* {*C*_1_, …, *C*_*ℓ*_}. *For every* 1 ≤ *i* ≤ *ℓ, the set* 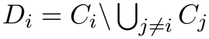 *is a series class in M, provided this set is non-empty*.

*Proof*. Let *e* ∈ *D*_*i*_. By Theorem 4.10, any two elements of *D*_*i*_ form a cocircuit, so *D*_*i*_ lies in the series class of *e*. Conversely, let *f*≠ *e* be in series with *e*, so that {*e, f* } is a cocircuit. Since *f* is not a coloop, it lies in the support of some kernel vector, and hence, as the circuit vectors of *C*_1_, …, *C*_*d*_ span the kernel, in some *C*_*j*_. If *j*≠ *i*, then *C*_*j*_ ∩ {*e, f* } = {*f* }, contradicting Lemma 2.25; so *f* lies only in *C*_*i*_, that is, *f* ∈ *D*_*i*_.

One major consequence of Theorem 4.10 is the following result that is a generalisation of [SF10, Theorem S3.15].

### Corollary 4.13.

*Let N* = (*S, C, ℛ*, **k**) *be a mass action system of arbitrary deficiency admitting a positive steady state* 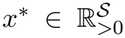. *If y, y*^*′*^ ∈ *C*^*′*^ *are complexes and there is a set of basis circuits ℬ such that y, y*^*′*^ *are contained in only one circuit in ℬ, then each positive steady state x*^*\*\**^ *of the system satisfies the equation*

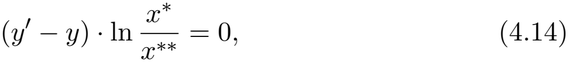

*where the quotient and the logarithm are taken componentwise*.

*Proof*. Take a fixed rate constant vector **k**. By Theorem 4.10, the flux steady-state ideal 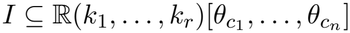 of *N* contains the binomial 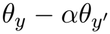 for some *α ∈* ℝ(*k*_1_, …, *k*_*r*_). Since *N* is a mass-action system, we have that 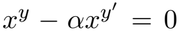 holds at steady-state. Any two positive steady-states *x*^*\**^, *x*^*\*\**^ then satisfy 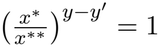. Taking the logarithm of both sides yields the equation in (4.14). □

**Remark 4.15**. For a deficiency-1 CRN *N* admitting a positive steady state the above theorem reduces to [SF10, Theorem S3.15]. Indeed, for any two non-terminal complexes *y, y*^*′*^ in such a network, the assumptions in 4.13 are satisfied since *t*^*\**^ ≤ dim ker 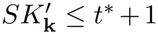, and the kernel already contains an independent set of vectors of size *t*^*\**^ supported on the non-trivial terminal strong linkage classes. Since no non-terminal complexes appear in the supports of the vectors in this independent set, for a positive steady-state to exist, we must be able to extend this independent set to a basis of the kernel by including an additional basis vector whose support contains all the non-terminal complexes (see Figure 3). This means we may find a set of basis circuits for the complex matroid such that all non-terminal complexes are contained in exactly one circuit, hence every pair of non-terminal complexes *y, y*^*′*^ satisfies (4.14).

**Figure 3:**
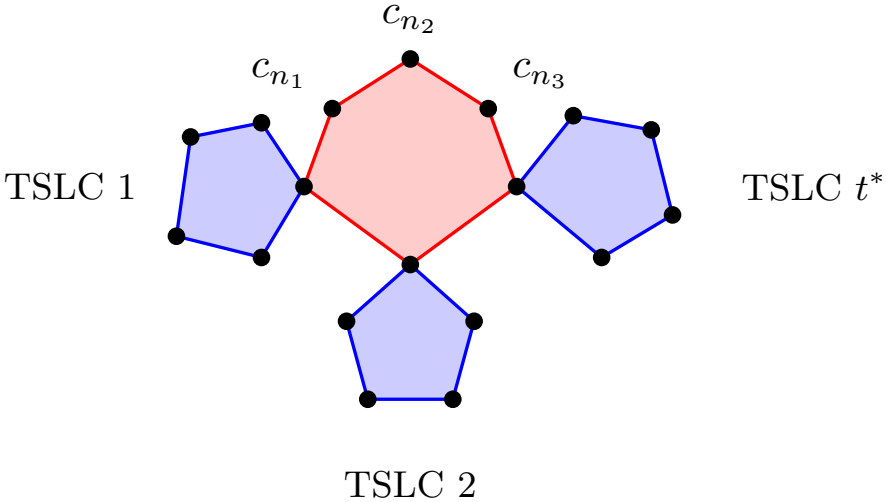
The pattern of circuits for a deficiency-one CRN with multiple non-trivial TSLCs admitting a positive steady state. The red polygon depicts the circuit corresponding to the additional basis vector and the vertices exclusively in this polygon (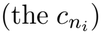) correspond to all the non-terminal complexes in the network.

Corollary 4.13 also helps with detecting absolute concentration robustness (see [SF10]) in networks as we will next show.

### Definition 4.16.

(ACR and CRR). Let (*S, C, ℛ*) be a complex factorisable CRN that admits at least one positive steady state. We say the network exhibits *absolute concentration robustness* (*ACR*) in a species *s* ∈ *S* if the concentration of *s* is the same at every positive steady state. Similarly, it exhibits *concentration ratio robustness* in a pair of species *s*_1_, *s*_2_ ∈ *S* if the ratio of the concentrations of *s*_1_ and *s*_2_ is the same at every positive steady state.

### Corollary 4.17.

*Let N be a CRN with a complex factorisable kinetics and let ℬ be a set of basis circuits. Assume y, y*^*′*^ ∈ C^*′*^ *are two reactant complexes that are contained in exactly one circuit in ℬ. Then*

i. *If y*^*′*^ *is the null complex, then θ*_*y*_(*x*) *will have the same value at every positive steady state and this value depends only on reaction rate constants*.
ii. *If N is equipped with mass action kinetics and y, y*^*′*^ *differ in only one species (that is y*^*′*^ − *y is a multiple of a single species), then N exhibits ACR for that species*.

*Proof*. These statements are immediate consequences of Theorem 4.10. By that theorem, there is a binomial 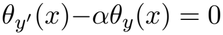 for some *α* ∈ ℝ(*k*_1_, …, *k*_*r*_). For (i), if *y*^*′*^ is the null complex then by definition 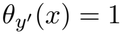 and we deduce that *θ*_*y*_(*x*) is a constant.

To prove (ii), let *y*^*′*^ − *y* be a multiple of *s* ∈ *S*. Using the fact that *θ*_*y*_(*x*) = *x*^*y*^ and 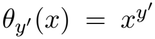, we get 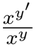 is a power of *x*_*s*_ equal to the constant *α*, proving the statement. □

We may rephrase Corollary 4.17 part (ii) and generalise it to a criterion for CRR in terms of series classes as follows.

### Corollary 4.18.

*For a mass action system N admitting a positive steady state with complex matroid M, let y, y*^*′*^ *be two reactant complexes in a series class of M. Then*

1. *if y* − *y*^*′*^ *is a multiple of a single species, then N exhibits ACR for that species*,
2. *if y* − *y*^*′*^ *is a difference s*_1_ − *s*_2_ *of two species s*_1_, *s*_2_, *then N exhibits CRR for these two species. In particular, the network has CRR for any two species within a single series class*.

*Proof*. Part 1 is exactly Corollary 4.17 part (ii) and part 2 is proved using a similar argument.

## 5 Two biological examples

In this section, we will apply the matroid-theoretic tools we have developed to two biochemical reaction networks. In each example we have used Macaulay2 [GS] and its two packages <monospace>ReactionNetwork</monospace> [Hil+] and <monospace>Matroids</monospace> [Che] to compute and study the complex matroid of the CRN in question. The code we have used is available on the GitHub repository [MSA26]. The repository also includes an interactive Jupyter notebook containing the code that can be run online.

### 5.1 The *EnvZ-OmpR* two component system

The first biochemical reaction network we will consider is the deficiency-2 EnvZ-OmpR two-component system N_EnvZ*−*OmpR_ in Figure 4. This two-component system network is present in bacteria such as *E. Coli* or Klebsiella and is responsible for the osmoregulatory mechanism within the cell. Here X and Y are the EnvZ and OmpR proteins (the two components) with Xp and Yp being their phosphorylated forms.

**Figure 4:**
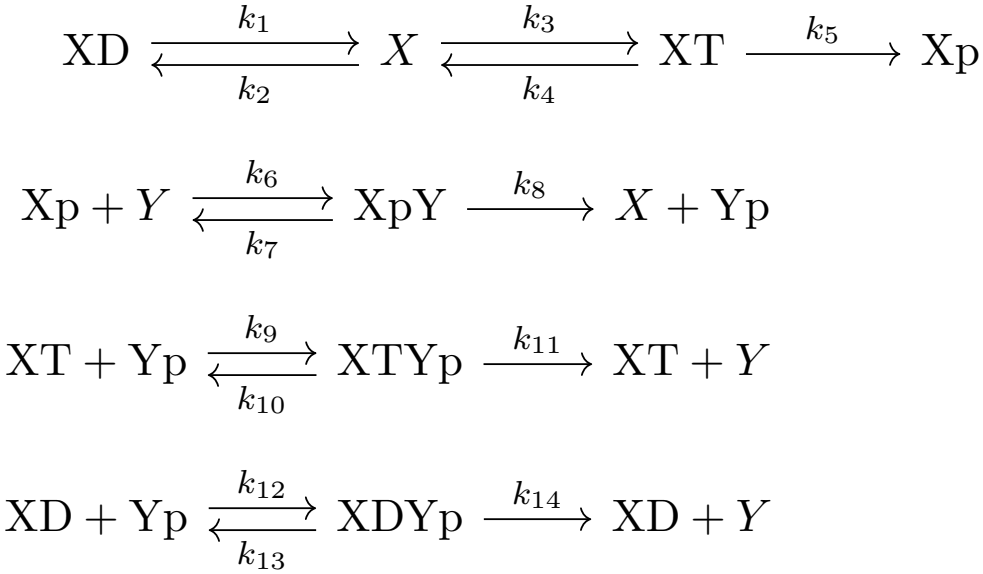
The EnvZ-OmpR two component system

**Figure 5:**
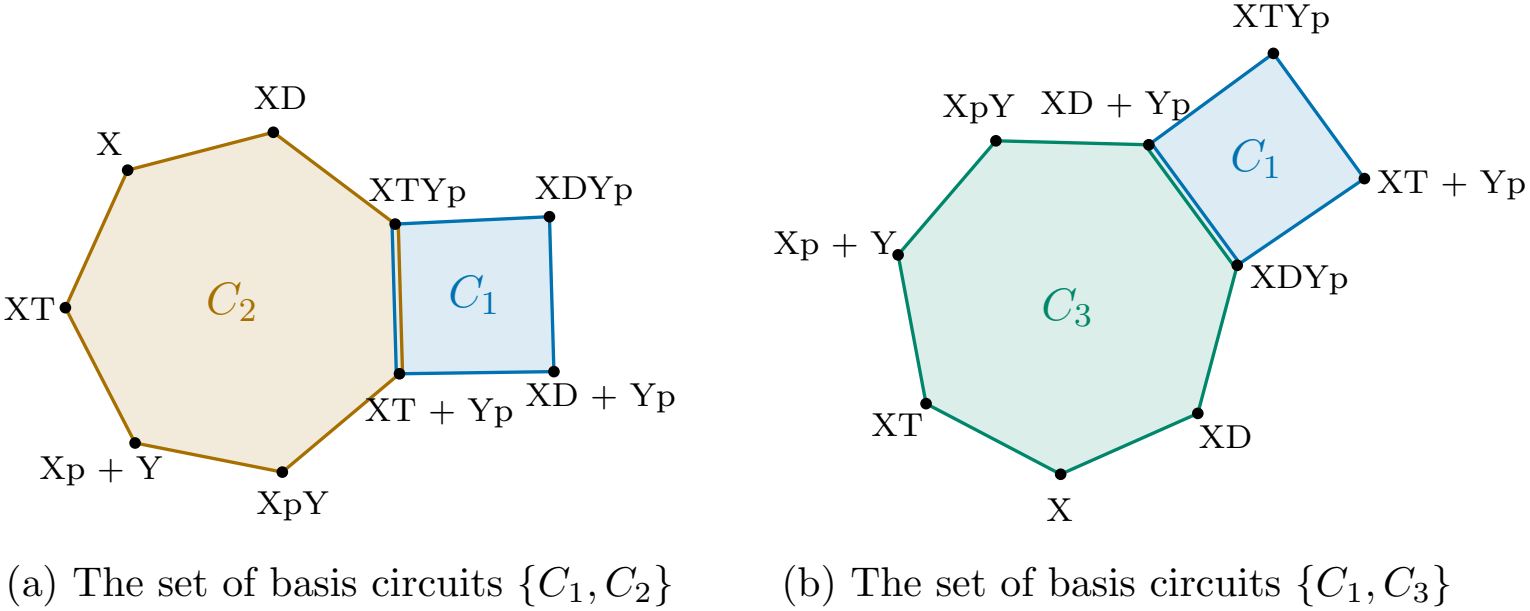
The overlapping patterns of circuits in two sets of basis circuits for the EnvZ-OmpR CRN.

We first assume only that N_EnvZ*−*OmpR_ has complex factorisable kinetics. The complex matroid *M* of N_EnvZ*−*OmpR_ is a matroid of rank 7 on the 9 reactant complexes. This matroid has three circuits

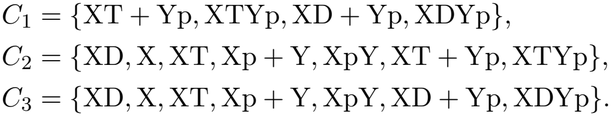

The size of any set of basis circuits equals the corank *r*(*M*^*\**^) = 9 − 7 = 2. Two such sets of basis circuits are shown in Figure 5. By looking at one of these figures, say Figure 5a, we immediately see that the flux steady-state ideal *I* is not binomial as the circuits are not disjoint. Moreover, by Theorem 4.8, the sparse polynomials have at most 3 terms, hence any sparse generating set for the flux steady-state ideal contains at least one trinomial. There are no monomials in *I* since every reactant complex (every element of the matroid ground set) is present in at least one basis circuit, so there are no coloops.

We can even deduce what the sparse polynomials are from these figures. By Proposition 4.12, whenever we have a set of basis circuits (say {*C*_1_, *C*_2_}), the set of complexes present exclusively in one circuit (say in *C*_1_ or *C*_2_) gives a series class. Therefore we get the following series classes of *M* from both figures

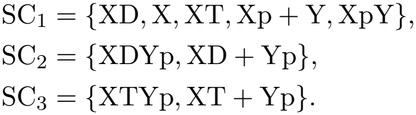

Since these series classes cover the whole ground set (that is, the set of reactant complexes), there are no other series classes. Having the series classes in hand (which we could have also obtained by looking at all cocircuits of *M* of size 2) we see that we have a binomial for each pair of complexes in a series class (for example, *θ*_*X*_ − *αθ*_XD_ for some constant *α* ∈ ℝ(*k*_1_, …, *k*_14_)). Furthermore, a sparse trinomial will involve one complex per series class, since a trinomial involving two complexes from the same series class will reduce to a binomial. So even though we have many such trinomials, up to swapping complexes within a series class, there is really only one sparse trinomial 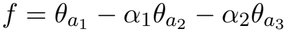 where *a*_*i*_ is any representative in SC_*i*_.

Next, assume the CRN is equipped with mass action. We immediately see that the CRN exhibits CRR in every pair of species in {XD, X, XT, XpY} by Corollary 4.18 which we can also read off from each of the Figures 5a and 5b by noting that these species are present in exclusively one circuit in each diagram.

Moreover, the trinomial *f* reduces to a binomial. To see this, take *a*_1_ = XD, *a*_2_ = XD + Yp, and *a*_3_ = XT + Yp. Since {XD, XT} is a cocircuit (both species being in the same series class), the monomial kinetic terms corresponding to *a*_2_ and *a*_3_ are equal up to a constant in R(*k*_1_, …, *k*_14_), and *f* becomes a binomial involving *x*_XD_, *x*_XD_*x*_Yp_. We can then conclude two things: The steady-state ideal *I*_ss_ is binomial and since XD and XD + Yp differ in the single species Yp, the network exhibits ACR for Yp. We note that we deduced binomiality without having to compute a Gröbner basis for *I*_ss_.

### 5.2 The central metabolic pathway of *Escherichia Coli*

Next we consider the mass action CRN N_Ecoli_ in Figure 6 modelling the central metabolic pathway of *E. Coli*. This network was proposed in [Ish+07] and we use the modified version as used in [MF15]. In the former, the authors conclude based on experimental data that *E. Coli* exhibits a robust metabolic network against perturbations, both in response to growth rate and gene disruptions. One of our tasks will be to use the cocircuits of the complex matroid of this network to systematically find chemical species for which the network exhibits ACR.

**Figure 6:**
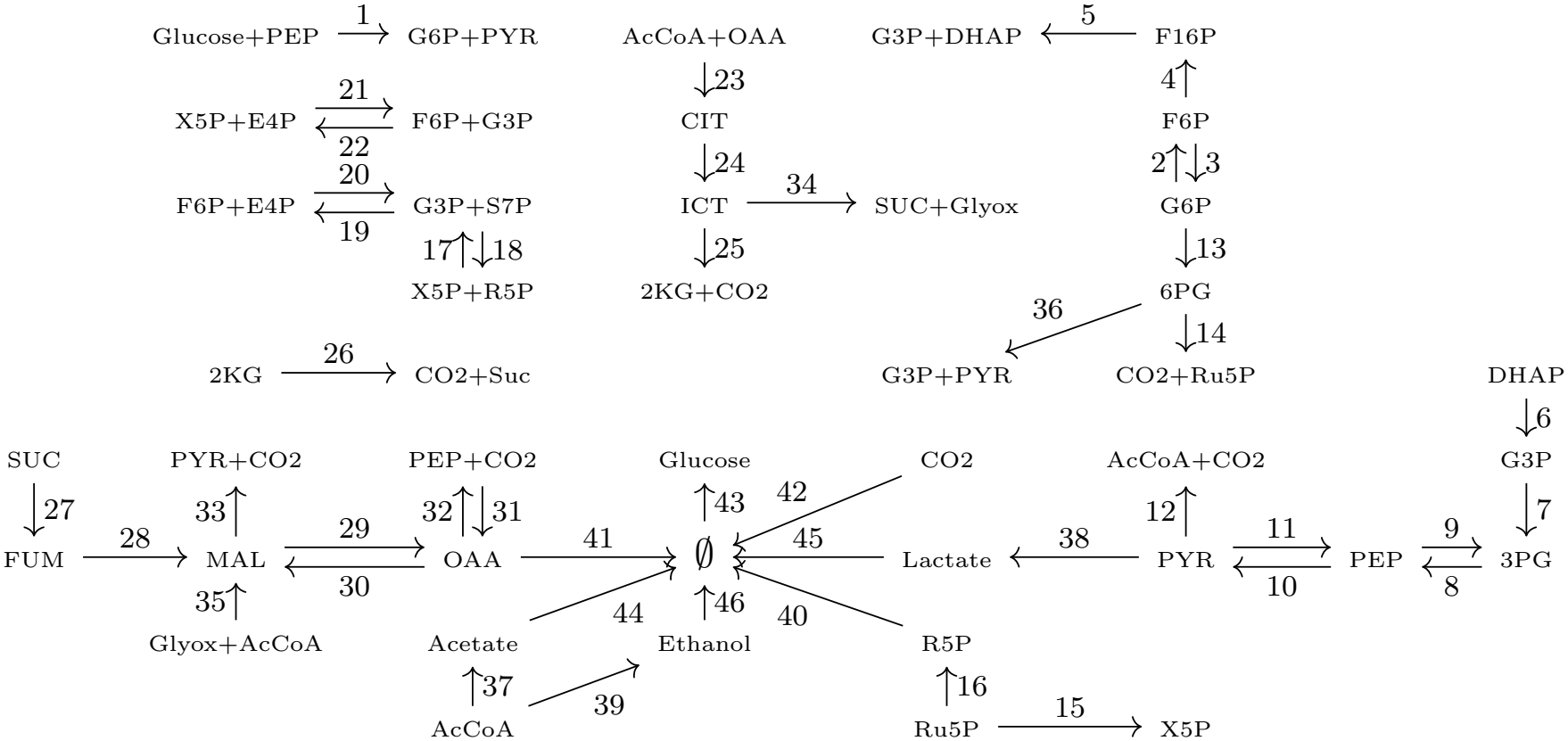
The central metabolic pathway of *E. Coli*

There are 28 species, 44 complexes, and 46 reactions in *N*_Ecoli_. The network has 7 linkage classes and the rank of its stoichiometric matrix is 28. As a result, it has deficiency *δ* = 44 − 28 − 7 = 9.

The complex matroid *M* of *N*_Ecoli_ is of rank 28 on the 33 reactant complexes *C*^*′*^. Its corank is therefore 5, equal to dim ker 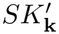 which is the size of every set of basis circuits for the network. The matroid has no coloops, and hence there are no monomials in the flux steady-state ideal.

Figure 7 shows the overlapping pattern of a set of basis circuits. Note that the null complex ∅ is exclusively in circuit *C*_5_. By using Theorem 4.10 or Corollary 4.17, we obtain that the network exhibits ACR for every single-species complex that is also exclusively in *C*_5_. This means *N* exhibits ACR in all of the species G6P, F6P, F16P, DHAP, G3P, 6PG, Ru5P, R5P.

**Figure 7:**
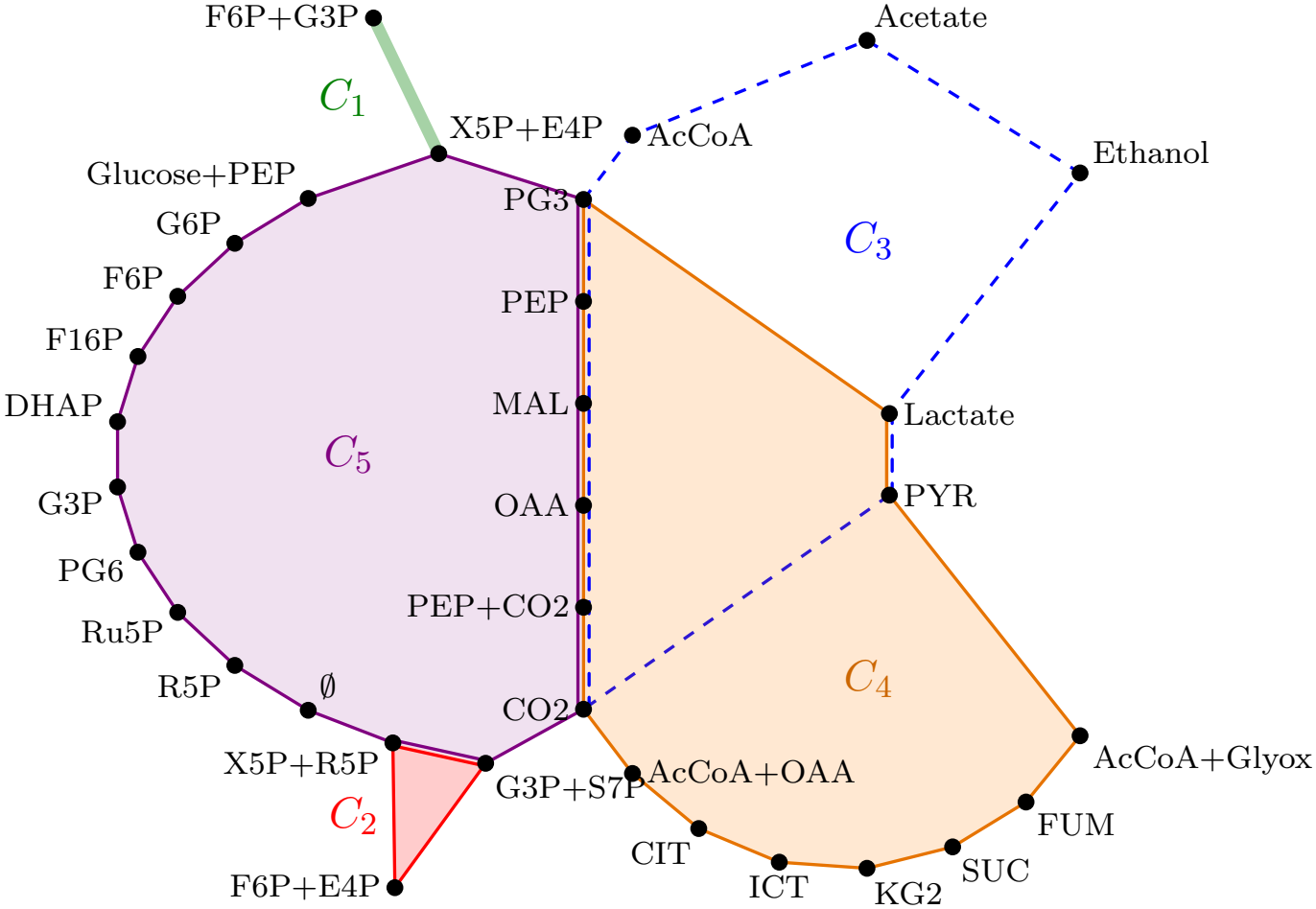
Overlapping pattern of a set of basis circuits for *E. Coli* central metabolic network. The network exhibits ACR for each complex exclusively on the *C*_5_ circuit since it pairs with the null complex in a cocircuit of size 2.

As mentioned in Section 1, sparse equations in the linear span of the rate equations (also called complex linear invariants in the literature) can help with model selection and deciding whether a biochemical reaction network matches experimental data. Binomials are especially useful in this regard as they show direct relationships between the species concentrations at steady state. Cocircuits of size 2 show for which pairs of complexes we have a sparse binomial relationship. That being said, the set of all cocircuits might be too large to work with. For instance, the matroid *M* has 70 cocircuits of size 2.

In order to summarize the information in this large set it is more helpful to use the series classes of *M* .

There are 16 series classes in *M* . The non-trivial ones are

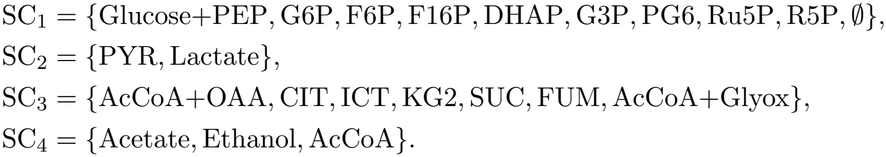

The complexes not showing up in any of the above, that is PG3, PEP, X5P+R5P, G3P+S7P, F6P+E4P, X5P+E4P, F6P+G3P, MAL, OAA, PEP+CO2, CO2, each make up a series class of size 1. The CRN exhibits CRR in every pair of species within a series class by Corollary 4.18, which can also be read off from Figure 7. For instance, Acetate and Ethanol are in the same class (hence their ratio is constant at every steady state). Equivalently, these two species are present exclusively in one circuit *C*_4_ in the diagram.

The matroid *M* has 115 cocircuits of size 3. Here we will focus on those involving the null complex. Note that if {*i, j, k*} ⊆ *C*^*′*^ forms a cocircuit and *i* ∼ *i*^*′*^ for some *i*^*′*^ ∈ *C*^*′*^ (here ∼ is the equivalence relation in Definition 2.23), then {*i*^*′*^, *j, k*} will also be a cocircuit. Thus we may only write down cocircuits of size 3 involving the null complex up to the equivalence relation ∼. These are

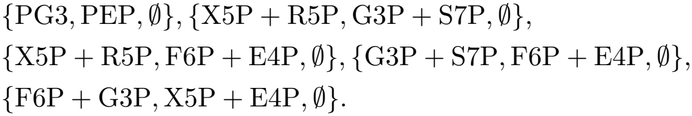

To see how each of the above could help in model selection, the cocircuit {PG3, PEP, ∅} states that the concentrations of PG3 and PEP lie on a line not passing through the origin with slope and intercept depending on the reaction rate constants. Empirical data for the network must support this geometric condition, otherwise the model is not accurate and needs to be changed.

There are 4774 and 1632 cocircuits of sizes 4 and 5, respectively. The matroid has no larger cocircuits. This is consistent with the upper bound 6 for the number of terms of the sparse equations of the flux steady state ideal predicted by Theorem 4.8. Indeed, the incidence graph for the set of basis circuits in Figure 7 has a single connected component with 5 vertices. We will not use cocircuits of size greater than 3 here in this section.

## 6 Concluding remarks

Biological systems are unique in the natural world in their ability to adapt to unpredictable environments, resist harmful disturbances, and engender robust performance in the face of perturbations to external stimuli and to their internal molecular componentry. The identification of general structural principles that govern the ability of a biochemical reaction network to exhibit various forms of robustness is a longstanding problem of central importance to mathematical biology.

We approach this problem here from a matroid-theoretic vantage point which, as we demonstrate, can reveal all the sparse steady-state invariants for a CRN, including many that reveal the presence of robust concentrations, and robust concentration ratios. Indeed, this approach makes clear that the set of sparse steady-state invariants is encoded entirely in the circuit-cocircuit structure of the complex matroid attached to the CRN. Structurally, circuits arise from two distinct sources: (i) hidden cycles (or ‘circulations’) in the flow of biochemical information through the CRN, created precisely by deficiency; and (ii) graph-based cycles supported precisely on terminal strong linkage classes (TSLCs). In CRNs with a single TSLC per linkage class, each unit of deficiency, and each non-trivial TSLC contributes exactly one element to a set of basis circuits; these might be compressed into a strictly smaller set of basis circuits for CRNs with multiple TSLCs per linkage class. The dual objects, cocircuits, give the sparse steady-state invariants of the CRN.

In contrast to previous approaches which require ad hoc elimination strategies, or heavy case-by-case computer algebra (e.g. Gröbner basis computation) (e.g. [Kar+12; Mac+15]), the approach we describe here suggests a combinatorial dictionary, where structurally encoded biochemical circulations correspond to matroid circuits, where sparsity patterns in steady-state invariants are encoded by matroid cocircuits, and where robustness is ‘hard-wired’ into basis-circuit membership.

Moreover, the overlapping patterns of basis circuits – for which we provide many diagrammatic illustrations (see, e.g., Figures 1, 2, 3, 5, and 7 – provide a vivid pictorial summary of the structural sources of sparse steady-state invariants of the CRN. CRNs satisfying the partitioning kernel basis condition [Pér+12, Condition 3.1], for instance, are precisely those with a fully disjoint (non-overlapping) set of basis circuits. The overlapping of circuits, on the other hand – the more typical case in biological CRNs – directly controls the ‘size’ of steady-state invariants (Theorem 4.8).

Additionally, the collection of complexes that appear together in the ‘free’ (non-overlapping) components of sets of basis circuits encodes a series class of the complex matroid (Proposition 4.12). Not only can these series classes be read directly off sets of basis circuits diagrams, but they immediately capture many forms of robustness in the CRN. Indeed, since all complexes in a single series class pair together in a binomial sparse linear invariant, it follows that all monomolecular complexes belonging to the same series class as the null-complex exhibit ACR – independently of the choice of reaction kinetics. For the same reason, any two complexes in a single series class that differ by a single species, exhibit ACR (subject to a suitably factorizable reaction kinetics, such as mass-action kinetics) – providing a deficiency-agnostic generalisation to the Shinar-Feinberg theorem [SF10, Theorem S3.15].

Likewise, any two monomolecular complexes within a series class exhibit a robust concentration ratio at steady state. Importantly, our analysis of the deficiency-two EnvZ-OmpR CRN shows that more subtle instances of ACR may be detected in a Gröbner-free manner, systematically, with direct connection to CRN structure, without recourse to prior knowledge on the contributing complexes (cf. [Kar+12]).

## Acknowledgements

We acknowledge Aboriginal and Torres Strait Islander people as the Traditional Owners of the unceded lands on which this paper was written on. We pay respect to Elders past, present and future.

All authors are investigators in the Australian Research Council (ARC) Centre of Excellence for the Mathematical Analysis of Cellular Systems (MACSYS) and acknowledge support from the ARC, project CE230100001. Robyn Araujo also acknowledges support from ARC projects FT190100645 and DP230100485.

## References

[AL18] Robyn P Araujo and Lance A Liotta. “The topological requirements for robust perfect adaptation in networks of any size”. In: Nature communications 9.1 (2018), p. 1757.

[AL23a] Robyn P Araujo and Lance A Liotta. “Design principles underlying robust adaptation of complex biochemical networks”. In: Computational modeling of signaling networks. Springer, 2023, pp. 3–32.

[AL23b] Robyn P Araujo and Lance A Liotta. “Universal structures for adaptation in biochemical reaction networks”. In: Nature Communications 14.1 (2023), p. 2251.

[BSV26] Alex Blokhuis, Peter F Stadler, and Nicola Vassena. “Stoichiometric recipes for periodic oscillations in reaction networks”. In: Proceedings of the Royal Society A: Mathematical, Physical and Engineering Sciences 482.2340 (2026).

[CGK20] Daniele Cappelletti, Ankit Gupta, and Mustafa Khammash. “A hidden integral structure endows absolute concentration robust systems with resilience to dynamical concentration disturbances”. In: Journal of the Royal Society Interface 17.171 (2020), p. 20200437.

[Che] Justin Chen. Matroids: computations with matroids. Version 1.7.0. A Macaulay2 package available at “https://github.com/jchen419/Matroids-M2”.

[CK15] Carsten Conradi and Thomas Kahle. “Detecting binomiality”. In: Advances in Applied Mathematics 71 (2015), pp. 52–67.

[CTF06] Gheorghe Craciun, Yangzhong Tang, and Martin Feinberg. “Understanding bistability in complex enzyme-driven reaction networks”. In: Proceedings of the National Academy of Sciences 103.23 (2006), pp. 8697–8702.

[Dic16] Alicia Dickenstein. “Biochemical reaction networks: an invitation for algebraic geometers”. In: Mathematical congress of the Americas. Vol. 656. Contemp. Math. 2016, pp. 65–83.

[DK09] Mirela Domijan and Markus Kirkilionis. “Bistability and oscillations in chemical reaction networks”. In: Journal of Mathematical Biology 59.4 (2009), pp. 467–501.

[ES96] David Eisenbud and Bernd Sturmfels. “Binomial ideals”. In: (1996).

[Fei19] Martin Feinberg. “Foundations of chemical reaction network theory”. In: (2019).

[FS25] Elisenda Feliu and Anne Shiu. “From chemical reaction networks to algebraic and polyhedral geometry—and back again”. In: Combinatorial, Computational, and Applied Algebraic Geometry: A Tribute to Bernd Sturmfels 111 (2025), p. 193.

[GS] Daniel R. Grayson and Michael E. Stillman. Macaulay2, a software system for research in algebraic geometry. Available at http://www2.macaulay2.com.

[Gro+16] Elizabeth Gross et al. “Algebraic systems biology: a case study for the Wnt pathway”. In: Bulletin of mathematical biology 78.1 (2016), pp. 21–51.

[Gun10] Jeremy Gunawardena. “Biological systems theory”. In: Science 328.5978 (2010), pp. 581–582.

[HM22] Bryan S. Hernandez and Eduardo R. Mendoza. “Weakly reversible CF-decompositions of chemical kinetic systems”. In: Journal of Mathematical Chemistry 60.5 (2022), pp. 799–829. doi: 10.1007/s10910-022-01332-z.

[Hil+] Cvetelina Hill et al. ReactionNetworks: A Macaulay2 package. Version 1.0. A Macaulay2 package available at https://github.com/Macaulay2/M2/tree/stable/M2/Macaulay2/packages.

[Ish+07] Nobuyoshi Ishii et al. “Multiple high-throughput analyses monitor the response of E. coli to perturbations”. In: Science 316.5824 (2007), pp. 593–597.

[JA21] Cailan Jeynes-Smith and Robyn P Araujo. “Ultrasensitivity and bistability in covalent-modification cycles with positive autoregulation”. In: Proceedings. Mathematical, Physical, and Engineering Sciences 477.2252 (2021), p. 20210069.

[Kar+12] Robert L Karp et al. “Complex-linear invariants of biochemical networks”. In: Journal of theoretical biology 311 (2012), pp. 130–138.

[LKN23] Damoun Langary, Anika Küken, and Zoran Nikoloski. “The effective deficiency of biochemical networks”. In: Scientific reports 13.1 (2023), p. 14589.

[Mac+15] Adam L MacLean et al. “Parameter-free methods distinguish Wnt pathway models and guide design of experiments”. In: Proceedings of the National Academy of Sciences 112.9 (2015), pp. 2652–2657.

[Mit20] B. S. Mityagin. “The zero set of a real analytic function”. In: Mathematical Notes 107.3 (2020), pp. 529–530. doi: 10.1134/S0001434620030189.

[MF15] Atsushi Mochizuki and Bernold Fiedler. “Sensitivity of chemical reaction networks: A structural approach. 1. Examples and the carbon metabolic network”. In: Journal of Theoretical Biology 367 (2015), pp. 189–202. issn: 0022-5193. doi: 10.1016/j.jtbi.2014.10.025. url: https://www.sciencedirect.com/science/article/pii/S0022519314006158.

[MSA26] Ahmad Mokhtar, Haripriya Sridharan, and Robyn Araujo. Matroidtheoretic analyis of chemical reaction networks in Macaulay2. https://github.com/ahmad-mokhtar/crn-matroid-approach-code. 2026.

[Oxl11] James G. Oxley. Matroid Theory. 2nd ed. Oxford University Press, 2011. doi: 10.1093/acprof:oso/9780198566946.001.0001.

[Pér+12] Mercedes Pérez Millán et al. “Chemical reaction systems with toric steady states”. In: Bulletin of mathematical biology 74.5 (2012), pp. 1027–1065.

[SF10] Guy Shinar and Martin Feinberg. “Structural sources of robust-ness in biochemical reaction networks”. In: Science 327.5971 (2010), pp. 1389–1391.

[TF21] Angélica Torres and Elisenda Feliu. “Symbolic proof of bistability in reaction networks”. In: SIAM Journal on Applied Dynamical Systems 20.1 (2021), pp. 1–37.

